# Retention and Release of a Giant RTX Adhesin

**DOI:** 10.64898/2026.12.14.773855

**Authors:** Yu Fu, Denize Favaro, George A. O’Toole

## Abstract

LapA cell surface localization is required for irreversible attachment of *Pseudomonas fluorescens* Pf0-1 during biofilm formation. The current model proposes that the giant repeats-in-toxin (RTX) adhesin LapA is held at the surface as a stalled type-1 secretion intermediate, threaded through its outer membrane channel and retained at the surface by a folded N-terminal retention module (RM). This N-terminal RM can be cleaved by the periplasmic protease LapG, releasing LapA from its tether and thus the cell surface. Here, we validate an AlphaFold 3 model of the RM using solution NMR. The folded RM is 32.2 Å across at its narrowest, significantly wider than the LapE channel, which is maximum of 30.4 Å across and 5.2 Å at the periplasmic gate. The folded elements of LapA predicted to be on either side of the LapE channel set the bounds for how far LapA can slide within the channel, which is confirmed by mutational analysis. Molecular dynamics simulations shows that a short helix upstream of the LapA cleavage motif facilitates LapA-LapG interaction, which is consistent with our mutational analysis. Together, these results describe a LapA N-terminal domain that is too wide to leave the LapE channel, a linker domain long enough for the adhesin to slide within this channel, and a LapG cleavage motif whose accessibility can be modulated by the length of the linker.

**Significance Statement:** *P. fluorescens* is a widely distributed bacterium found in various environments from the rhizosphere to clinical samples and serves as a model organism for studying biofilm formation. The ability of the cells to initiate biofilm formation is dictated by the fate of the cell-surface associated adhesin LapA. Combining experimental and computational approaches, this work sheds light on the dynamics on the least characterized region of LapA, its periplasmic, N-terminal retention module, during adhesin retention and release. The features of the RM are key for understanding LapA’s retention and release, and thus the control of biofilm formation for this broadly conserved adhesin family.

## Introduction

The ability of bacteria to form biofilms conveys numerous survival advantages (1–3) and for many organisms, the commitment to a surface requires one or more large adhesins. Across the proteobacteria, that role is often filled by giant repeats-in-toxin (RTX) proteins exported by type I secretion system (4, 5). Two such proteins have been identified in *Pseudomonas fluorescens* Pf0-1: LapA and MapA (6). We have shown that cells lacking LapA, though still able to contact a surface, fail to establish irreversible attachment and therefore cannot initiate biofilm formation (7, 8). MapA appears to play a role in the formation of the mature biofilm (6).

LapA is one of the largest proteins encoded by the *P. fluorescens* Pf0-1 genome. It is more than 500 kDa and the bulk of the protein is a central domain built from 37 repeats of ∼100 amino acids (Figure 1A). After its synthesis in the cytoplasm, the LapA adhesin is transported to the cell surface, C-terminus first, via a dedicated type 1 secretion system (T1SS). The secretion signal on the C-terminus likely binds to the inner membrane complex LapBC, an ATPase and a periplasmic membrane fusion protein, respectively. The binding is thought to trigger the assembly of the LapBCE complex spanning both the inner and the outer membrane, thus forming a continuous channel for the export of the substrate (5, 9) (Figure 1B).

**Figure 1.**
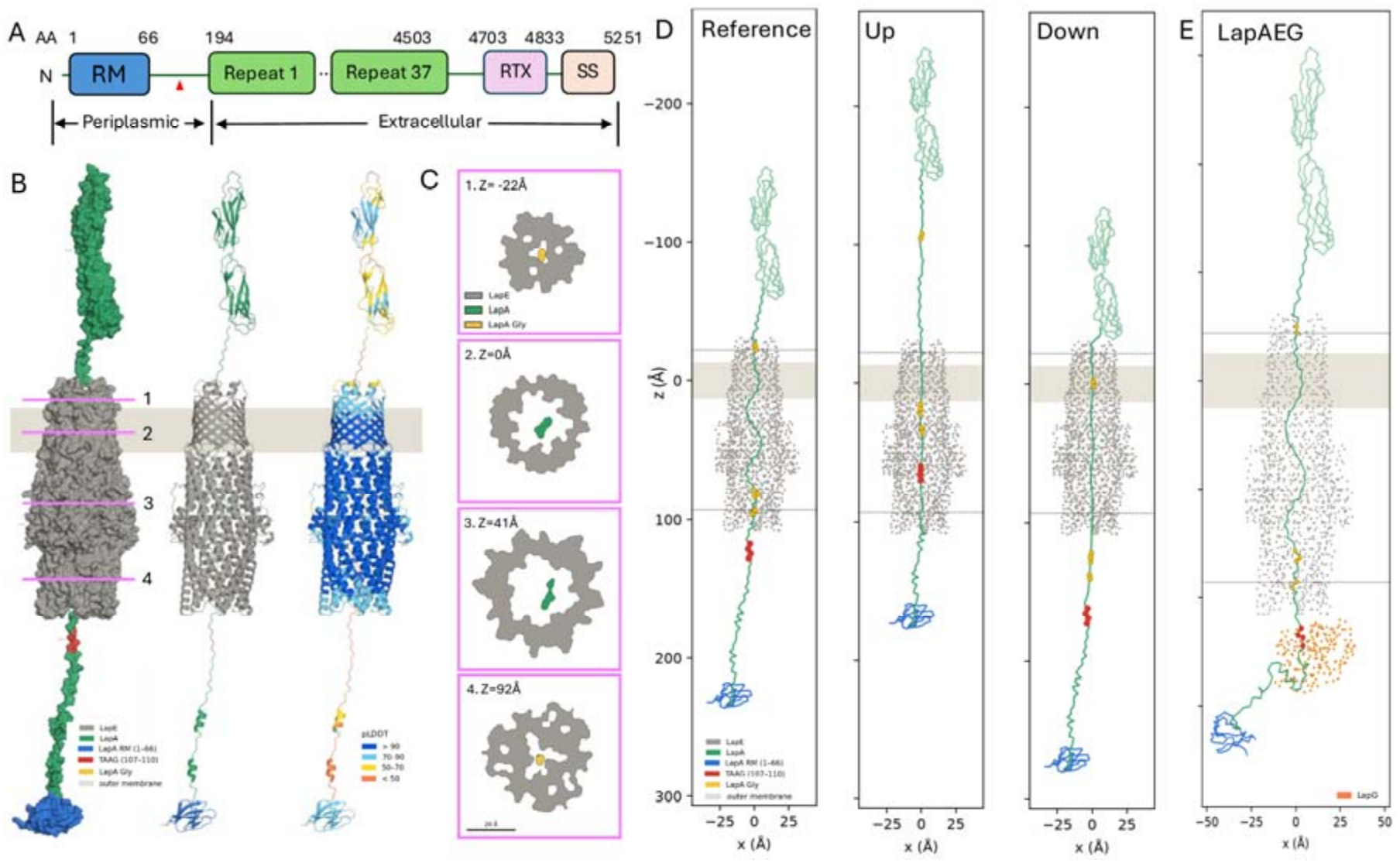
Model of LapA N terminus threaded through the LapE outer membrane pore. (A) Schematic diagram of the full-length LapA protein (not to scale). Bottom diagram shows protein localization of the LapA protein when on the cell surface. (B) The LapA_AA1–369_–LapE trimer model, in three renderings of one view: molecular surface (left), ribbon (center), and ribbon colored by AlphaFold 3 per-residue confidence (pLDDT, right). For the molecular surface diagram LapE is shown in grey; LapA in green, with the N-terminal retention module (RM, LapA_AA1–66_) in blue, the TAAG proteolysis motif (LapA_AA107–110_) in red, and the glycines of PolyG1 (AA 117–123) and PolyG2 (AA 159–160) in yellow. LapA aa 67–173 were modeled to thread through the outer membrane porin. Confidence colors of those residues describe the predicted conformation and not the one drawn. (C) Two-dimensional cross sections at four marked heights (magenta lines, B): the extracellular constriction at the exit of the β-barrel (z=−22 Å), the middle of the outer membrane (z=0 Å), the middle of the periplasmic α-barrel (z=41 Å) and the periplasmic gate (z=92 Å). Each cross-section illustrates the intersection of the plane with the van der Waals surfaces of the proteins. (D) Three positions of LapA relative to LapE, drawn as the C_α_ trace of LapA (colors as in B) and the Cα positions of the LapE trimer (grey dots). Reference positions PolyG1 and PolyG2 at the two ends of LapE are shown in yellow. Up and Down views show the respective travel limits of LapA, each obtained by sliding LapA along the channel axis until a folded element meets LapE. Position of the outer membrane is shown in light grey and the two constrictions (z = +92.8 and −22.2 Å) are shown with dashed lines. (E) LapG (C_α_ positions, orange) placed on the TAAG site of the reference model. The LapA–LapG complex is predicted by AlphaFold 3 separately with the full-length LapG and LapA_AA72-120_, grafted in as a rigid body.

T1SS is conventionally considered to be a one-step process, exporting a substrate from the cytoplasm to the environment with no periplasmic intermediate (10). The translocation of LapA must not follow this rule because the adhesin is anchored to the cell surface via its N-terminal domain anchored in the LapE outer membrane protein. LapA can be processed in the periplasm at its N-terminal di-alanine motif by the LapG periplasmic protease (11, 12). We previously showed using thermal melting and SEC-MALS-SAXS assays that the N-terminal domain of LapA is a stable, folded domain (5). We proposed that this folded module cannot pass through LapE and therefore plugs the channel from the periplasmic side, holding the di-alanine motif proximal to the periplasmic side of the outer membrane while the large ∼100 AA repeats domain, required for surface adhesion, are displayed on the exterior of the cell (5) (Figure 1A,B). As a result, we termed the N-terminal folded domain of this adhesin the “LapA retention module” (LapA-RM) or simply the RM.

The release of LapA from the cell surface is regulated by the periplasmic protease LapG. LapG is a calcium-dependent cysteine protease that cleaves LapA at a di-alanine motif near the LapA N-terminus, roughly 40 residues downstream of the end of the RM (11, 13) (Figure 1A,B), releasing the adhesin from the cell surface into the supernatant. However, for cells in a biofilm, LapG is sequestered by the inner membrane bound cyclic-di-GMP effector protein LapD. High levels of cytoplasmic cyclic-di-GMP, which is typically associated with the biofilm state (14), drives a conformational change in LapD that facilitates LapG binding to its periplasmic domain and thus limit the availability of this protease, resulting in the surface retention of LapA and therefore driving bacterial adhesion.

The proposed model for the stalled LapA adhesin anchored in LapE is based in part on the study of other organisms. For example, TolC of *Escherichia coli*, served as the basis of a structural model for LapE. Furthermore, the structure of the retention module domain of the ice-binding adhesin MpIBP of *Marinomonas primoryensis* has been determined (PDB 5IX9) (15) and served as a template for modeling the LapA-RM (5). Here we use a combination of structural, computational and genetic studies to illustrate the surprisingly dynamic nature of the N-terminal region of LapA, which is conserved among a broadly conserved family of RTX adhesins.

## Results

### The folded elements of the LapA N-terminus limit its travel through the pore as the outer membrane channel LapE and only likely admits an extended polypeptide

As outlined above, our current model proposes that during the process of secretion, the LapA RM folds into a stable structure in the periplasm that is wider than the LapE outer membrane pore, stalling LapA secretion and anchoring the adhesin to the cell surface. Downstream of the Lap-RM is a proposed linker region, approximately 130 residues in length, that lies between the RM and the first 100 aa repeats adhesion domain. This linker is predicted to be loosely structured (Figure 1A,B). The outer membrane pore of LapE is predicted to be approximately 135 Å in length, from the periplasmic gate to the extracellular constriction, which roughly corresponds to 40 residues for an unstructured peptide chain. Interestingly, we noticed two patches of glycines (^117^GGxxGGG^123^, ^159^GG^160^) spaced roughly 40 residues apart on LapA. Therefore, we proposed that the glycine patches are likely localized at the two ends of the LapE pore, maximizing the conformation’s entropy. We further hypothesized that this unstructured ∼135 aa region of LapA is free to slide up and down the pore; recall that the LapE pore likely accommodates ∼40 residues. We tested this proposed geometry by modeling the LapA N-terminus threaded through a LapE trimer in silico to define the limits of travel for the N-terminus of the adhesin within the channel.

We first modeled the LapA N-terminus region together with a trimer of LapE (based on homology to TolC (16) using AlphaFold 3 (Fig. 1B). We chose LapA_AA1–386_, which deliberately included the first two 100 aa repeats, to include what we predict is the entire membrane-spanning region of the N-terminus of the adhesin. As expected, the LapE trimer was reliably predicted with a reasonable confidence score (Fig. 1B, right, average pLDDT = 89.2), likely due to the availability of models of its structural homologs (17, 18). We next modeled the N-terminal domain of LapA. The confidence level for the flexible linker was quite low (average pLDDT = 49.3, with slightly higher scores for the two short helices, see below). This low score was not unexpected as the AlphaFold algorithm is not suited for modeling highly dynamic, conformational ensembles of unstructured domains (19). AlphaFold multimer modeling of LapA_AA1–386_ and the LapE trimer initially generated a prediction with reasonably shaped folded domains, but the complex structure is noticeably inconsistent with our current mechanistic model, which is expected given that there is no experimentally verified structure of a stalled type 1 substrate together with its porin. As a result, we next manually repositioned the linker to thread through the channel. The modeled channel is 140 Å long and with “entrance” and ‘exit” at points 115 Å apart: a periplasmic gate at the tip of the α-helical barrel (5.2 Å across) and a constriction at the exit of the β-barrel (4.4 Å across; Fig. 1C). Constrictions this narrow admit a polypeptide only when it is unstructured and in an extended conformation. In other words, a secondary structure as small as an α-helix, with an average diameter of 10 Å (20), would likely block the entrance into the channel.

The length of the channel also mandates the number of residues that can reside within. At an average of roughly 3.5 Å per residue for an extended polypeptide (21), the 41 residues from Gly118 to Gly159 extends to ∼135 Å, the approximate length of LapE from pore entrance to exit. These 41 residues are bounded by two glycine patches mentioned above, so-called PolyG1 (aa117–123) and PolyG2 (aa159–160), and in the reference model we built, the two patches sit at the two constrictions, one near the entrance and exit of the LapE channel, respectively (Fig. 1D, Reference). This organization largely agrees with our previous estimation of roughly 40 residues using a TolC model in place of LapE (5).

Because our working model of LapA retention does not strictly limit the relative position of the adhesin within the channel, we further explored how far LapA could slide by translating this protein along the LapE channel axis in each direction until a folded element was too large to pass through the constrictions as each end of the LapE channel, yielding two additional structures (Fig. 1D). We found that outward travel of LapA (Fig. 1D, Up) ends when a short helix upstream of the LapG cleavage motif reaches the periplasmic gate. As a result, the cleavage motif is pulled approximately 30 Å into the channel, but the retention module remains in the periplasm. Because that helix is predicted with low confidence, we also built the outward limit with the predicted helix, as well as an adjacent small helix, unfolded. The RM therefore becomes the stoppage point, and the cleavage motif is drawn around 110 Å past the LapE periplasmic gate (SI Appendix, Fig. S1). In contrast, inward travel stops when the first 100 aa repeat of LapA comes in contact with the extracellular opening of the LapE pore, leaving the LapG cleavage motif roughly 70 Å into the periplasm (Fig. 1D, Down).

To test whether the periplasmic protease LapG can engage the cleavage motif while LapA is held in the channel, we grafted the AlphaFold 3 model of LapA residues 72–120 bound to LapG onto the reference model assuming that LapG binds proximal to the cleavage motif. In this reference model, LapG sits on the di-alanine cleavage motif just beyond the periplasmic mouth of LapE without contacting the channel (Fig. 1E). In contrast at the outward limit of LapA sliding (Fig. 1D, Up) the di-alanine motif lies inside the channel, which physically blocks LapG access to the LapA cleavage site. Together, these models indicate that LapE admits LapA only as an extended chain, that folded elements on either side of the linker set the bounds for how far LapA can slide within the LapE channel, and that across this range of LapA movement, the LapG di-alanine cleavage site moves between positions where it is accessible in the periplasm and where it is positioned inside the LapE channel, out of the reach of the periplasmic LapG protease.

### Solution NMR validates the backbone conformation and strand pairing of the AlphaFold 3 predicted structure of the retention module

AlphaFold 3 predicts the isolated RM (LapA_AA1–66_) with moderate confidence (mean pLDDT 91.8), as eight β-strands arranged in two antiparallel sheets. We therefore determined whether NMR data from the purified module aligned with this model (Fig. 2). The ¹H–¹CN HSQC spectrum of the ¹³C,¹CN-labeled RM was well dispersed, as expected of a folded protein, and we assigned the backbone amides of 62 of its 64 non-proline residues from triple-resonance spectra (Fig. 2A). The two unassigned residue, Ser2 and Ser3, sit at the N terminus ahead of the first β-strand, where amide protons often exchange with water too quickly to be detected (22).

**Figure 2.**
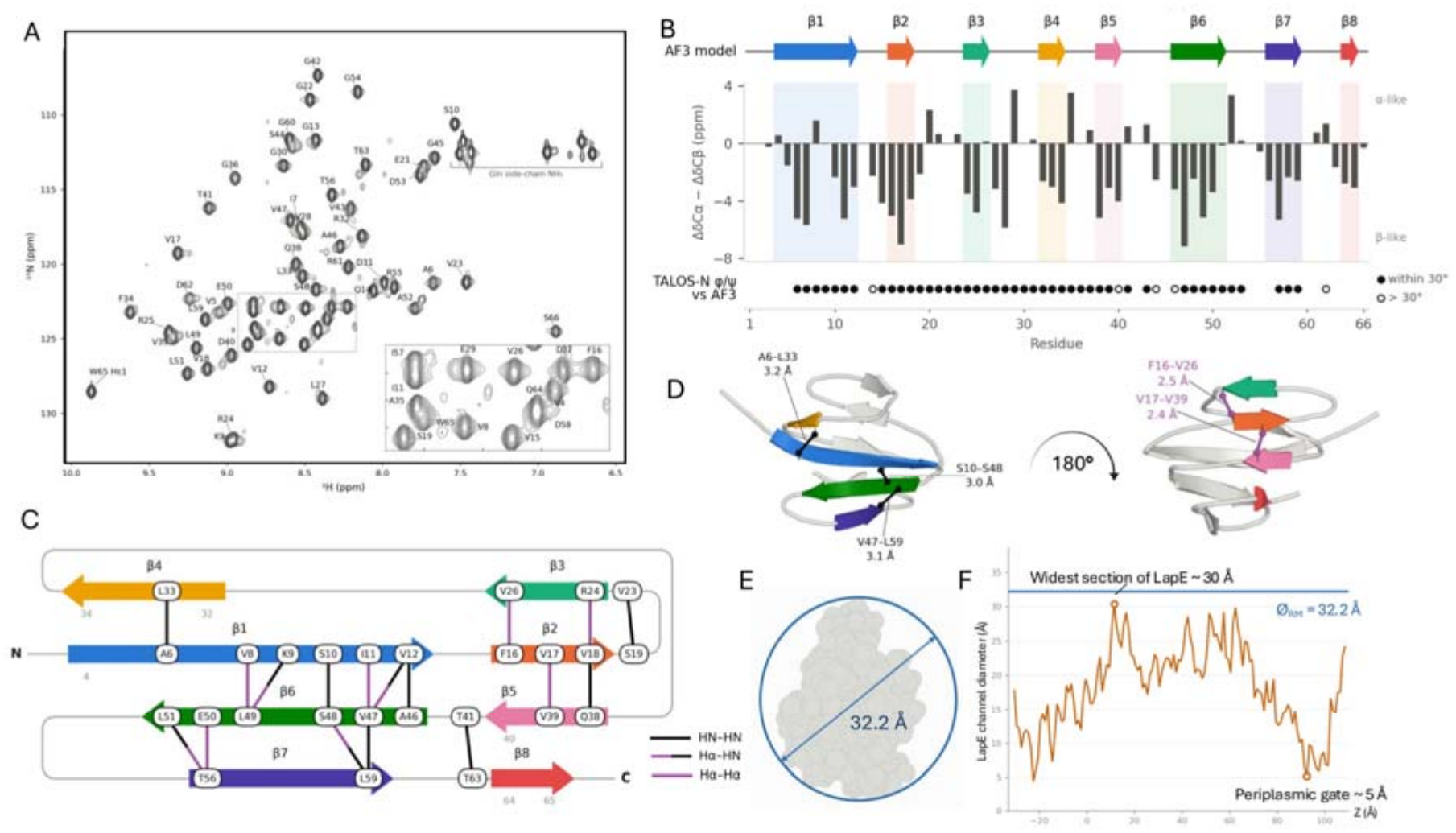
NMR validates the LapA retention module structure predicted by AlphaFold 3: the retention module is wider than the LapE channel. (**A**) ¹H–¹CN HSQC of ¹³C,¹CN-labeled RM (LapA_AA1–66_), recorded at 800 MHz and 293 K. Backbone amides are labelled with assignments from triple-resonance spectra (HNCACB, CBCA(CO)NH), which cover 62 of the 64 non-proline residues (V4–S66; S2 and S3 are unassigned). The bracket marks Gln side-chain NHC peaks. Dashed box shows an enlarged view of the crowded region. (**B**) LapA-RM backbone chemical shifts compared against the AlphaFold 3 model. Top: the eight β-strands of the model (DSSP). Middle: secondary chemical shifts, ΔδC_α_ − ΔδC_β_, relative to the TALOS-N random-coil values; negative values indicate β-like, and shading marks the AF3 strands (no bar for Glycine residues). Bottom: TALOS-N backbone torsion angles for residues with a confident prediction; a filled circle indicates the φ and ψ angles both lie within 30° compared to the model, an open circle indicates that at least one does not. (**C**) Strand topology of the AF3 model with the cross-strand NOEs that support its predicted residue pairing. Each cross-strand Hα–Hα (magenta), HN–HN (black) and Hα–HN (magenta/black) pair that the model places in close contact were compared with the same pair shifted by one or two residues along either strand. Lines connect the 17 pairs whose NOE was stronger than that of any shifted version (P = 7.9 × 10⁻C; Methods); together they cover every strand pairing in both sheets. NOEs are from 3D ¹CN- and ¹³C-edited NOESY-HSQC spectra (120 ms mixing, 800 MHz, 298 K). (**D**) Two views of the AF3 model (colors as in B). Five of the contacts from C are selected to be drawn with the inter-proton distances. (**E**) The validated RM viewed down the axis of its smallest enclosing cylinder. Each grey disc represents one of its 488 heavy atoms, drawn at the van der Waals radius. The blue circle, 32.2 Å across, is the cylinder’s cross-section and the narrowest outline the fold presents in any orientation. (**F**) Free diameter of the LapE channel in the AF3 model of the LapE trimer, plotted along the channel axis. z=0 marks the middle of the outer-membrane hydrocarbon core. The blue line is the RM diameter from E. Open circles mark the widest point of the channel (30.4 Å, z=11.5 Å) and the periplasmic gate as modelled (5.2 Å, z=92.5 Å).

Two features of the predicted structural model can be interrogated with the NMR spectra. The first is local backbone conformation. Using DSSP 4, an algorithm for protein secondary structure assignment, we assigned 33 out of the model’s 66 residues to β-strands (Fig. 2B, top). At 29 of these 33 residues, the secondary C_α_ and C_β_ shifts were β-like, and Val4, Val8 and Val26 are among the least extended strand residues in the model (φ = −68° to −76°, against a median of −110°), and Lys9 forms a β-bulge in strand β1, an extra residue with near-α-helical torsion angles that has no partner on the facing strand. From the experimental data, backbone torsion angles derived from the chemical shifts via TALOS-N fell within 30° of the model’s angles, in both φ and ψ, for 44 of the 49 residues predicted with confidence (median deviation of 6°). All five residues that fell outside of the predicted angles are at the ends of the β-sheets. Four of the five residues lie in the same region of the Ramachandran plot as the model and differ in φ alone. The fifth, Asp62, is the one confidently predicted residue at which the shifts and the model disagree on backbone conformation. This residue lies in the turn leading into the last β-sheet, so the disagreement concerns the shape of the coiled-turn, not the pairing of strands tested below.

The second feature that can be validated with experimental results is which of the residues face each other across neighboring strands, and for this analysis we used the nuclear Overhauser effects (NOEs). An NOE signal is observed between two protons that are close to each other in space, typically within 5 Å (23). The signal weakens steeply as the residues move apart. Across each pair of neighboring strands on the RM, the model places particular protons 2.4–3.5 Å apart. If a strand were paired one or two residues out of step, the protons facing each other would be a shifted version of each predicted pair, and the shifted pair, not the predicted one, would give the stronger NOE. We therefore compared the NOE of each predicted pair with those of the same pair shifted by one or two residues along either strand. Of the 35 proton-proton pairs the model predicts, 21 could be measured, and for 17 of these the predicted pair gave the strongest NOE signal (SI Appendix, Fig. S2). These 17 pairs span every strand pairing in both sheets (Fig. 2C and D). Together, these data indicate that the purified RM is folded, with the backbone conformation and strand pairing consistent with the AlphaFold 3 model.

### The folded retention module, in any orientation, is wider than the LapE channel

With its fold supported, we used the predicted model to make measurements of the RM diameter. To be consistent with our “retention by obstruction” hypothesis requires the RM to only be wider than the channel at one point. Our model indicates that the narrowest points are the two constrictions (Fig 1C). Their widths, however, are the least certain dimensions of the entire channel: the periplasmic gate is closed by the tips of the channel’s coiled-coil helices, and in OprM, an outer-membrane channel of the same family, these helices twist to open the gate when the channel engages its inner membrane partners (24). The extracellular constriction is lined by residues that AlphaFold 3 predicts with lower confidence than most of LapE (Fig. 1B, right). We therefore asked whether the module is wider than the channel at any point along it, so that retention would not depend on either constriction.

We derived the narrowest cylinder that can enclose the RM, over all axis directions, and compared the diameter with the free diameter of the LapE channel along its length, measuring to the van der Waals surfaces of both proteins. The RM’s narrowest outline is 32.2 Å across (Fig. 2E). Every point along the channel is narrower (Fig. 2F). The periplasmic gate is 5.2 Å across and the extracellular constriction 4.4 Å, the channel between them has a median free diameter of roughly 20 Å, and even its widest point is only 30.4 Å, smaller than the smallest cylinder describing the RM. Together, these data indicate that the folded retention module cannot pass through LapE in any orientation without unfolding.

### Shortening the N-terminal flexible linker positions the TAAG motif at the periplasmic gate and increases biofilm formation

In our LapA-RM/LapE threaded model we defined the adhesin’s vertical sliding flexibility (Fig. 1D). Interestingly, we noticed that in the Up configuration, the LapG cleavage motif TAAG resides completely inside the channel, which would prevent proteolytic processing. Therefore, we hypothesized that if the cleavage motif can only be reached by LapG when LapA is positioned near the inward end of its travel (i.e., in the periplasm), a shorter linker should therefore position the cleavage motif closer to, or inside of, the mouth of the LapE channel. In other words, a shorter linker should position the cleavage motif inside the channel more frequently during the dynamic sliding of LapA. We therefore deleted 35 residues from the linker region of chromosomal *lapA* gene, resulting in a deletion of aa 160-194 (Fig. 3A,B). We termed this mutant Lap_Δflex_. The deletion removes the second half of the N-terminal flexible linker region together with about 20 residues of the first extracellular repeat of LapA (Fig. 3A,B). We first modeled the effect of the deletion by constructing a new LapA_Δflex_-LapE model. Threaded through LapE, the shortened linker in the “down” configuration (Fig. 3C) positions the LapG cleavage motif proximal to the periplasmic gate, and thus less accessible to the LapG protease.

**Figure 3.**
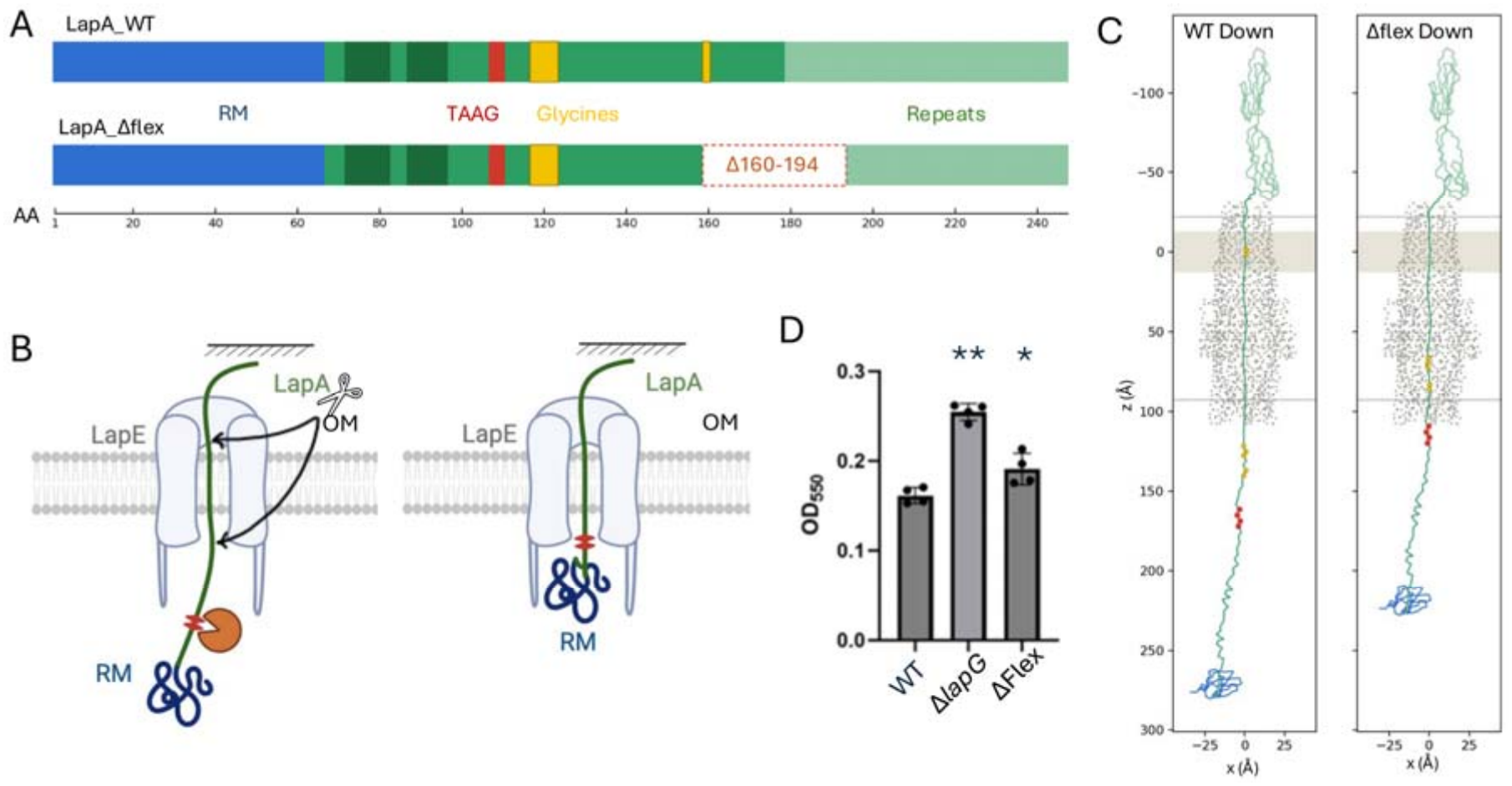
Shortening the LapA N-terminal linker region increases biofilm formation. **(A)** Schematic diagram of the wildtype LapA and LapA_Δflex_ constructs: the retention module (RM, blue), the two helices in the linker region (dark greens), the TAAG LapG-cleavage site (red), the glycine patches (yellow), and the repeat region (light green). Residues G160–T194 were deleted from the chromosome to generate LapA_Δflex_. **(B)** Cartoon rendering of the wildtype LapA and LapA_Δflex_ residing within and outside of the outer membrane channel. Scissor indicates the part of the protein deleted to shorten the flexible linker, which restricts the sliding of LapA and thus the accessibility of the LapG protease to the substrate. **(C)** LapA_Δflex_ threaded through LapE in its two sliding extremes, Up and Down (same color as Fig. 1D). In the Up state TAAG is held in the channel, and the shortened linker carries the TAAG processing site only just pass the periplasmic gate of LapE in the Down state. **(D)** Biofilm formation by wildtype Pf0-1, Δ*lapG*, and LapA_Δflex_ strain after 6 hours of growth in K10T medium is quantified by crystal violet staining (ODCCC). Bars are mean ± SD of 4 biological replicates, each the mean of 3 technical wells. Statistical significance was determined by one-way ANOVA with Tukey’s multiple-comparisons test (*, p < 0.05; **, p < 0.01).

As we predicted given the positioning of the AA cleavage site of LapA, the level of biofilm formed by the LapA_Δflex_ strain is increased compared to the wild type. After 6 h static growth in K10T medium, LapA_Δflex_ has a significantly higher level of biofilm formed than the wild-type *P. fluorescens* Pf0-1, although still less than a *lapG* mutant, in which LapA is completely unprocessed (Fig. 3D). An intermediate level of biofilm formed might be expected as LapG can still engage with the cleavage motif of the LapA_Δflex_ construct in the Down-most configuration (Fig. 3C).

### Deleting a short helical motif upstream of the TAAG displaces LapA from the LapG catalytic site in molecular dynamics simulations

Understanding the role of the RM in LapA-mediated biofilm biology requires understanding both retention and release of LapA from the cell surface. To that end, we investigated how the N-terminus of LapA interacts with its cognate periplasmic protease LapG. Our previous work showed that chromosomal deletion of a short helix on LapA (aa 87-96) increases the extent of the biofilm formed in vivo, phenocopying a *lapG* mutant (12). We therefore hypothesized that the helix stabilizes LapA-LapG engagement and thus facilitates cleavage, and release of, LapA by LapG. To gain insight into this LapA-LapG interaction, we performed an AlphaFold3 prediction of the complex structure of full-length LapG and a fragment from the LapA N-terminus that carries both the helix at aa 87-96 and the LapG di-alanine cleavage motif (LapA_AA72-120_).

The di-alanine of the cleavage motif is positioned in close proximity to the catalytic dyad, within 2.5–4.1 Å of the Cys84 sulfur atom and 3.2–3.6 Å of the His119 imidazole, and the dyad itself was arranged as a cysteine protease requires, with the sulfur 3.1 Å from His119 N^δ1^ (Fig. 4A) (25). The sulfur sits 3.5 Å from the carbonyl carbon immediately preceding the di-alanine cleavage motif, close enough for a nucleophilic attack (26), which indicates that the model is not simply a substrate positioned near an enzyme but one in which the chemistry could likely proceed.

**Figure 4.**
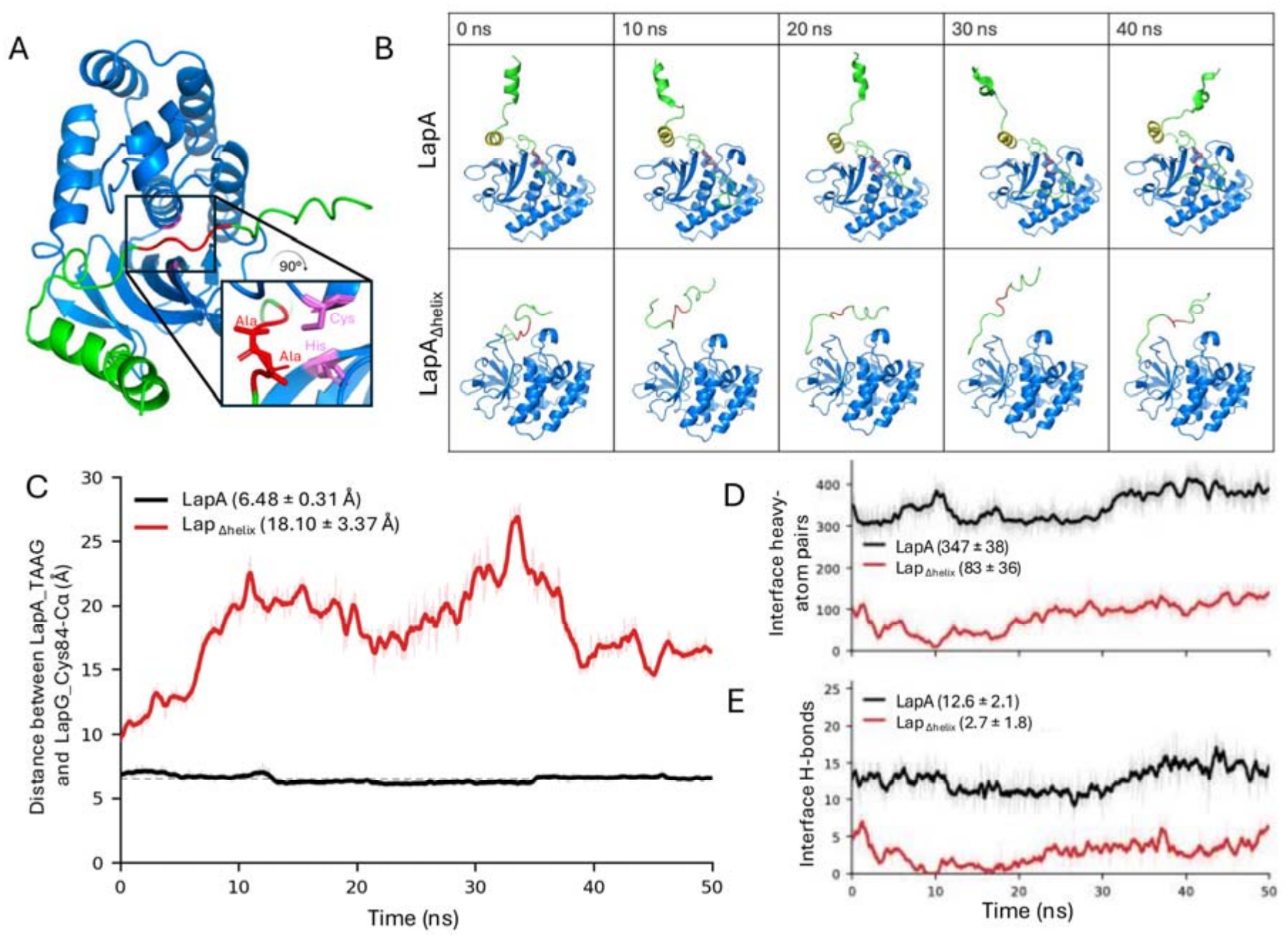
Short helical structure on LapA upstream of the catalytic motif is important for substrate binding during LapA-LapG interaction. **(A)** LapA_AA72-120_-LapG complex structure via Alphafold3. Full-length LapG is shown in blue. LapA is shown in green. Inset shows an enlarged view of the predicted catalytic site with the AlaAla motif colored in red and the catalytic cysteine and histidine residues of LapG colored in Magenta. **(B)** Selected frames from the 2 molecular dynamics runs (same color scheme as in A, helix colored in yellow). **(C)** Distance between the TAAG cleavage motif center of mass (LapA_AA107–110_) and C_α_ of LapG-Cys84 over 50 ns. Native (WT, Black) maintains a stable mean distance of 6.48 Å (dashed line), consistent with productive active site engagement throughout the simulation. For the Δhelix (Red), the TAAG motif rapidly dissociates, crossing the 10 Å pocket threshold within ∼3 ns and reaching a mean distance of 18.10 Å, indicating complete loss of catalytic positioning. **(D)** Inter-chain hydrogen bond counts over time. Native (WT) sustains a mean of 12.6 H-bonds per frame while Δhelix maintains only 2.7, an 80% reduction, reflecting near-complete disruption of the binding interface upon helix deletion. **(E)** Interface heavy-atom contacts within 4.5 Å over time. Native (WT) maintains a mean of 347 contacts compared to 83 in run 2, a drastic reduction, indicating the destabilization of the LapA–LapG interface.

To further explore the dynamics of LapA-LapG interaction, the predicted structure was solvated in a box of water and salt ions in silico, and molecular dynamics simulations performed with the open-source molecular simulation program OpenMM at 300 K. The Sec secretion signal of LapG was manually excised and the backbone was restrained to its starting position. LapA was allowed to move freely at the starting condition. We then performed the simulation with the same parameters on a construct of LapA lacking the helix at aa 87-96 of LapA. In that construct, which we termed LapA_Δhelix_, the helix was completely removed together with the 15 residues preceding this helical domain (aa 72–96).

The LapA motif of the full length, wild-type peptide (aa 72-120) was held in the active site of the LapG protein throughout the simulation (Fig. 4B, top; Fig. 4C, black). For the native LapA peptide, the distance from the center of mass of the TAAG cleavage motif to the C_α_ of the catalytic Cys84 was held at 6.50 ± 0.22 Å and never exceeded 7.8 Å over 50 ns. The heavy-atom pairs within 4.5 Å are held at a constant high of 382 ± 24 and the number of hydrogen bonds observed at the interface was 14.0 ± 2.0 (Fig. 4D and E, black, respectively). Simulation using the LapA_Δhelix_ construct exhibited a sharp contrast. We observed the LapA fragment drifting away from LapG within the first few nanoseconds (Fig. 4B, bottom). The distance between the cleavage motif and the catalytic site rose to 18.84 ± 3.35 Å, passing 10 Å within the first 2 ns (Fig. 4C, red). As expected, the number of heavy atom pairs fell to 113 ± 19 and the number of hydrogen bonds observed at the interface of LapA_Δhelix_ and LapG fell to 3.7± 1.4 (Fig. 4D and E, respectively). Part of the drop can simply be attributed to less chain length, however, per residue of LapA, contacts fell from 7.8 to 5.1 pairs, so the loss of the interface is not proportional to the loss of the peptide segment.

The predicted complex indicates that the intervening unstructured region of LapA must bend for the both the helix and the LapG cleavage motif to engage with LapG (Fig. 4A). Between the start of the binding helix and the end of the LapG cleavage motif lie 24 residues: 88.8 Å of chain. In the model we simulated, the start of the binding helix and the end of the cleavage are positioned roughly 20 Å apart. Binding therefore requires this part of LapA to fold back on itself by some 41 Å, bringing the helix and the cleavage motif onto one face of LapG (Fig. 1E). Together, these data indicate that the LapA residues upstream of the LapG cleavage motif are important for holding the TAAG cleavage motif in the LapG active site.

### Abolishing helicity weakens the LapA-LapG interaction but scrambling the sequence of residues has no detectable effect

We next set out to investigate whether the presence of the α-helix in LapA is contributing to stabilizing substrate binding, or alternatively, does the specific sequence that forms the domain play a role during LapA-LapG interaction. To address this question, we pursued three lines of investigation. First, LoopA (Q92P) and LoopB (L90N, Q92P, A95P) mutations introduce proline residues to abolish helicity at matched chain length, resulting in peptides within 31 and 4 Da of the native mass, respectively (Fig. 5A). We refer to these two mutants as “loops” as proline cannot support the backbone hydrogen bonding of an α-helix, so we expect the segment to persist as an unstructured loop of the same length. Second, we designed Scrambles 1, 2 and 3 with permutations of the native ten LapA_AA87-96_ (VEELQQAIAA) residues, so composition of the amino acids is fixed and only their order changes. AGADIR protein helical propensity analysis validates our design, showing the scrambled sequences maintain a helical propensity similar to that of wild type (Fig. 5A, AGADIR %). In contrast, addition of the loops lowers the helical propensity score markedly.

**Figure 5.**
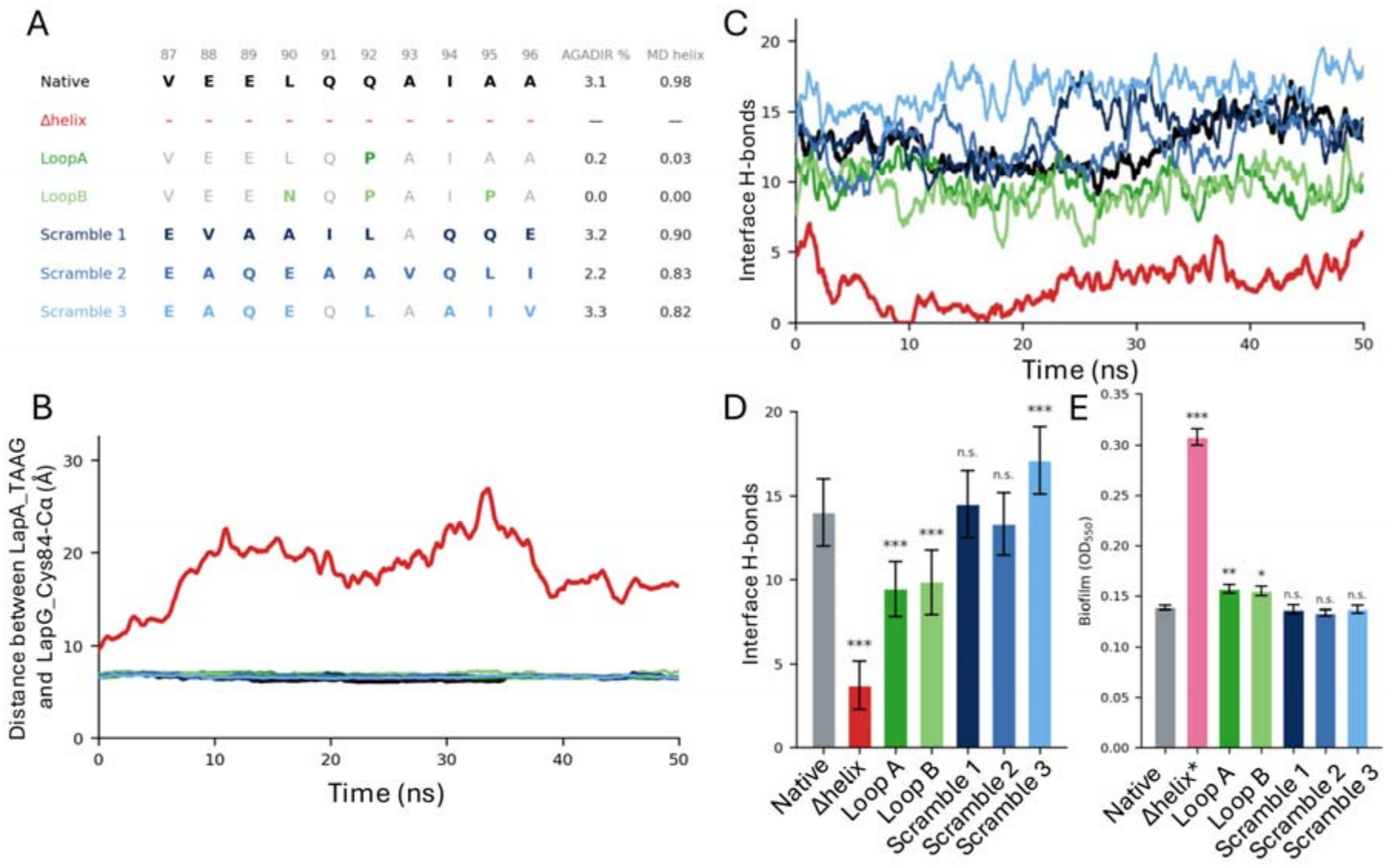
Helical structure of the segment upstream of the catalytic motif tunes the LapA–LapG interface. **(A)** The ten residues of the binding helix (native LapA_AA87–96_, VEELQQAIAA) replaced by six constructs. Scrambles 1–3 are permutations of the native composition, so amino acid content and summed helix propensity are matched; they differ from native at 9, 10 and 8 of the 10 positions, respectively. LoopA (Q92P) and LoopB (L90N, Q92P, A95P) introduce proline residues to abolish helicity at matched chain length, yielding variants within 31 and 4 Da of the native mass. Residues unchanged from native are shown in grey. AGADIR % indicates the predicted helical content of the isolated 10-mer in water. MD helix shows the Ramachandran α-region occupancy of the 10-mer over 30–50 ns within the LapG complex, where the helix is induced by binding. **(B)** Distance between the TAAG cleavage motif center of mass (LapA_AA107–110_) and the C_α_ of LapG-Cys84 over time. LapA_Δhelix_ (red line) is the only construct that leaves the active site, reaching a mean distance of 18.8 Å. All six other sequences are predicted to remain docked at 6.5–7.0 Å. **(C)** Inter-chain hydrogen bond count over time, colored as in A. **(D)** Mean inter-chain hydrogen bond counts over 30-50 ns. Error bars, ±1 SD of the per-frame count within each trajectory (not between-run error, as one trajectory was run per construct). Significance is calculated against native by Welch’s t-test on five time-averaged intervals per trajectory (***, p < 0.001; n.s., p ≥ 0.05; Methods). Mean hydrogen bonds for Δhelix, LoopA and LoopB fall to 3.7, 9.4 and 9.9 hydrogen bonds against native’s 14.0, while Scrambles 1 and 2 are statistically unchanged (14.5 and 13.3). **(E)** Biofilm formation by the chromosomal helix-replacement strains, measured by crystal violet staining and reported as ODCCC after 6 h of static growth in K10T medium at 30 °C. Bars are means of three biological replicates, each the mean of three technical wells; error bars indicate standard deviations. Construct order and colors match panel D, with one exception: LapA_Δhelix*_ is drawn in pink, because the strain assayed here was built by Boyd et al., deleting LapA residues 81–95, which is included as a control for the assay. One-way ANOVA across the seven strains gives F(6,14) = 564.4, p = 7.2×10C¹C. Asterisks are unpaired Welch’s t tests of each strain against wild type (***, p < 0.001; **, p < 0.01; *, p < 0.05; n.s., p ≥ 0.05).

Molecular dynamics simulations were performed with these constructs under the same parameters as outlined in Figure 4. In these simulations, the two loop constructs lost the helix, as intended, occupying the α region of the Ramachandran plot in 3% and 0% of frames over the analysis window against 98% for native and 82–90% for the scrambles (Fig. 5A). Each loop of the constructs nonetheless held the cleavage motif in the active site, 6.5 and 7.0 Å from the catalytic cysteine against 6.5 Å for the native protein, respectively, whereas deleting the whole segment moved this interface 12 Å (Fig. 5B). What changed instead was the quality of the interface: the number of hydrogen bonds at the interface fell from 14.0 in native, and 13.3–17.1 across the scrambles, to 9.4 and 9.9 for the two loop constructs (Fig. 5C and D). Heavy-atom contacts were reduced but to a lesser degree (316 and 299, respectively for LoopA and LoopB, against 369 ± 40 for the reference set).

To test whether these differences in the simulated interface produce a phenotype, we replaced the helix on the chromosome with the loop and scramble sequences and measured biofilm formation (Fig. 5E). After 6 h of static growth in K10T medium, both loop strains formed modestly more biofilm than the wild, whereas the three scramble strains were indistinguishable from native sequence. As a positive control we included the LapA_Δhelix strain (shown as Δhelix*, Fig. 5E) built for Boyd et al. (12), in which the residues 81-95 were removed. Recapitulating what Boyd et al. reported, this strain formed more than double the wild-type level of biofilm. The phenotypes follow the same trend as the simulations: deleting the helix results in a large defect in release, abolishing its helicity at matched chain length produces a small effect, and changing only the order of the residues while preserving helicity has no obvious consequences.

### Extending these findings to other Lap-like adhesins

LapA is not the sole substrate of LapG in *P. fluorescens* Pf0-1, and Lap-like adhesins are conserved across many organisms (5, 27). We previously identified a second substrate, termed MapA, and showed that LapG cleaves its N terminus in vitro (5, 6). We then identified MapA at the cell surface, noted that its N-terminus resembles that of LapA in predicted secondary structure, and has the conserved di-alanine LapG cleavage motif (6). We therefore have reason to believe that the Map system follows the same retention and release logic as the Lap system. The two N-termini are organized in a similar way: a folded retention module, followed by a linker carrying a short, predicted helix and the di-alanine motif, with the RTX repeats downstream (Fig. 6A). The short helix and the TAAG motif of the two adhesins align well (Fig. 6A, inset), and the N-terminal module of MapA is predicted to adopt a fold with a shape similar to the LapA RM, the two superimposing with an RMSD below 1 Å (Fig. 6B). At 32.7 Å across, the MapA-RM is also wider than the widest section of its own channel, MapE (29.1 Å), by an even larger margin than LapA within LapE. Together, our data are consistent with a model that *P. fluorescens* Pf0-1 also utilizes retention by obstruction mechanism for both of its large adhesins.

**Figure 6.**
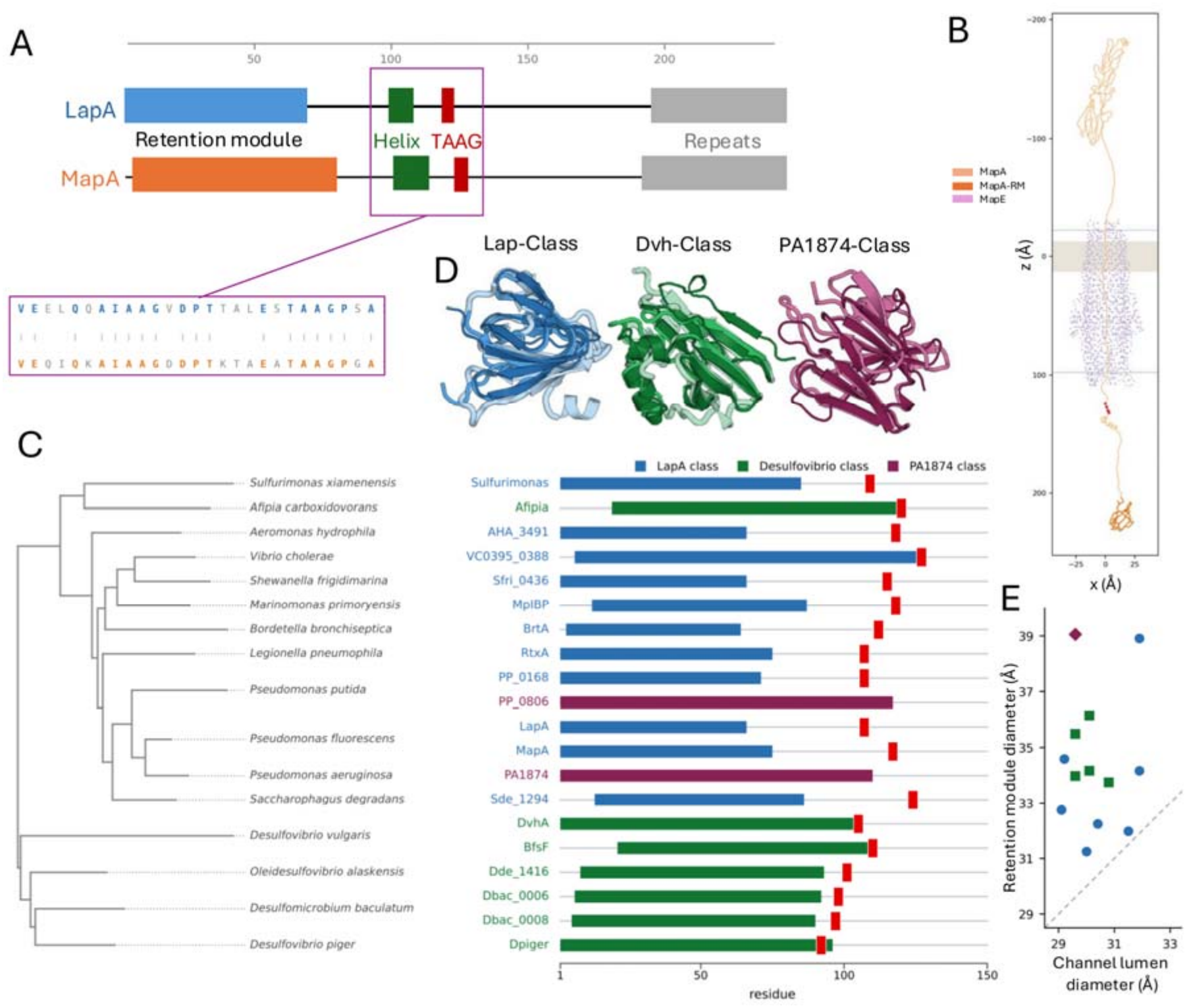
Structurally similar retention modules in other Gram-negative bacteria including the Map system, a second giant adhesin in Pf0-1. **(A)** Comparison of the domain organizations of the LapA and MapA N-termini. The retention module (LapA 1-66, blue; MapA 1-75, orange) is followed by a linker carrying a short, predicted helix (green) and the TAAG cleavage motif (red). Inset, pairwise alignment of the helix and motif (LapA 87-113, MapA 97-123). **(B)** The MapA N-terminus threaded through in the MapE channel, constructed in the same way as the Lap system: MapE C_α_ positions (light purple), MapA (light orange) with its retention module (orange) and the TAAG LapG processing motif (red). Shaded band, the outer membrane; dotted lines, the extracellular constriction and the periplasmic gate. **(C)** Retention module architectures across the phylogeny of the source organisms. Left, 16S rRNA neighbor-joining tree of the 16 source organisms. Right, the N-terminal 150 residues of 20 adhesins aligned to their organism; bars are the retention modules, colored by structural class (LapA class, blue; *Desulfovibrio* class, green; PA1874 class, purple), and red box marks the cleavage motif, absent in PA1874 and PP_0806. The 20 systems are summarized in SI Appendix, Table S1. **(D)** Superposition of the three structural classes of retention modules. **(E)** Retention module diameter plotted against the diameter of the cognate secretion channel, for 13 adhesin–channel pairs. The slope for a linear fit across the remaining 12 pairs (excluding PA1874) is +0.52 (R²=0.06, p=0.44); within the LapA class, +0.89 (R²=0.17, p=0.36); within the Desulfovibrio class, −0.71 (R²=0.11, p=0.58). These data therefore do not resolve whether module size tracks channel size.

We next asked whether this geometry extends beyond *P. fluorescens*. We previously described an in silico approach that identifies candidate LapG substrates by size, RTX repeat content, and the presence of a di-alanine motif between residues 80 and 150 (5). Re-running this analysis with over 251 genomes yielded 91 predicted substrates in 67 proteomes. The 20 modules we examined fall into three groups by structural similarity (Fig. 6C and D, SI Appendix, Table S1). The largest set contains the LapA and MapA modules together with that of MpIBP from *Marinomonas primoryensis*, the one module in this set for which an experimental structure has been solved (PDB 5IX9). A second group is centered on the *Desulfovibrio* adhesins. Neither group is confined to one lineage: the first spans the Gamma- and Betaproteobacteria and reaches into the Campylobacterota, and the second includes an alphaproteobacterial member, so the fold appears to cross phylum boundaries.

To examine and compare the dimensions between the RMs and their cognate channel, we next investigated the systems which the channel can be identified, either as a TolC-family outer membrane factor encoded near the adhesin gene or from a published secretion system assignment. An outer membrane porin is encoded within 30 kb of the adhesin gene in 47 of the 91 predicted substrates, indicating that the gene arrangement we describe for LapA and LapE is quite common. For 13 such pairs we modeled the N-terminal module of the adhesin together with the trimer of its own channel and measured both as we did for LapA and LapE. In every pair, the module is wider than the widest section of the channel encoded alongside it, by 0.5 to 9.5 Å (Fig. 6E, SI Appendix, Table S1). Interestingly, the one group that lacks the motif altogether, containing PA1874 of *P. aeruginosa* and PP_0806 of *P. putida*, also shows the largest size margin over its channel (9.5 Å).

## Discussion

Understanding how bacteria control the display of their surface adhesins is central to understanding how biofilms form and how they disperse. For the Lap system, that regulation is exerted on a single protein, LapA, after it has already been translocated to the cell surface, which makes the features of the periplasmic portion of LapA particularly important in understanding the molecular mechanism of how this retain/release decision is made. In this study, we modeled the N terminal region of LapA inside its own secretion channel, validated the retention module against solution NMR data, and showed that the module is wider than the channel at every point along its length. We also showed that the length of the linker sets how far the LapG cleavage motif can travel into the periplasm, and that a short helix upstream of this di-alanine cleavage motif likely holds LapA in the LapG active site.

The claim at the center of this model is the geometry of the LapA-LapE complex. The narrowest dimension that the folded retention module can present in any orientation is 32.2 Å, and the LapE channel is narrower than this width at every point along its length, including its widest section at 30.4 Å. The margin at that widest point of the LapE channel is small, 1.8 Å, and likely depends on how the two sheets of the RM pack against each other, which our NMR data do not establish. This it may be formally possible that the folded RM could pass through the LapE channel. It is also important to note that the RM is roughly six times wider than the opening of the LapE periplasmic gate, indicating that the N-terminal domain of LapA very likely cannot pass through this constriction. That being said, an experimental structure of the module within the pore, perhaps via single particle Cryo-EM or Cryo-tomography, would put these numbers on firmer ground.

A model that depends on the geometry outlined above also invites the question of the rigidity of the porin structure. Outer membrane pores, by default, adopt a closed conformation and open only when they engage their inner membrane partners (28, 29). For example, the periplasmic entrance of OprM, an outer membrane protein of *P. aeruginosa*, has been reported to measure roughly 25 Å across in the open structure versus approximately 3 Å when closed (24). Our predicted LapE trimer model appears to be in the closed state. We believe the closed state is the physiologically relevant one here, because the stalled adhesin must expose the cleavage site for the potential engagement of the periplasmic LapG protease. In other words, while LapA is retained on the surface, the outer membrane pore should no longer be in complex with the rest of the T1SS and thus be in the closed conformation. That said, our model does not rest on this reading: even at the reported open aperture of roughly 25 Å, a retention module at 32.2 Å across should encounter significant steric hindrance.

The range of sliding motion available to the adhesin inside the channel is not an incidental feature of this model and we believe that it carries two important consequences. First, as the di-alanine motif sits only a short distance downstream of the RM, sliding would allow this cleavage motif to move to a position in the periplasm where LapG can engage and cleave it, whereas the motif may more often sit inside the channel when the C terminus of the adhesin is engaged with a solid surface. In other words, since the RM serves as a physical obstruction, the downstream polypeptide chain must be able to slide in its channel in order for the adhesin to be processed. Perhaps more importantly, the long linker might be necessary for the RM to fold. The C-terminus of LapA is exported first, making the RM the last part of the protein to cross the inner membrane. It must fold in the periplasm after the bulk of the adhesin is already outside the cell in order for LapA to be retained on the cell surface. Although we lack the understanding of the temporal dynamics of RM folding and the rate of substrate export for this Type-1 secretion system, we suspect that the time it takes for the linker to be exported would likely be crucial for a mature RM to be generated.

The width of the channel explains why LapA stays at the cell surface, but what happens once LapG binds the cleavage motif of LapA? Boyd et al. found that removing the short helix upstream of the LapG cleavage motif resulted in a loss of LapA processing and this adhesin accumulating on the surface. Thus, loss of the helix resulted in enhanced biofilm formation, phenocopying a strain in which the di-alanine motif itself had been mutated (12). Our simulations attempt to shed some light on the mechanism of this phenotype. In MD simulations, removing the α-helical segment of LapA resulted in loss of LapA binding by LapG, whereas abolishing only its helicity left the binding motif appropriately positioned but cost the interface about a third of its hydrogen bonds. If the helix were strictly setting the position of the TAAG motif, the proline substitution “Loop” constructs should have displaced the cleavage site from LapG binding as did the LapA_Δhelix_ mutant. This is not the case. Thus, our results point to the helix likely playing a role in the affinity of binding. This reading sits well with the observation made by Boyd et al., which a predicted helix is conserved upstream of the cleavage site among most LapA-like adhesins (12).

Font et al. recently modeled LapG bound to several of its substrates, among them LapA, and found the helix docked against the β-sheet of LapG, with the conserved DP motif forming the turn that delivers the di-alanine motif to the catalytic triad (30). They proposed that this helix could serve as a second point of attachment, explaining why substrates carrying it are cleaved more efficiently. Our simulations support that hypothesis.

The same study also reports that in the two *Desulfovibrio vulgaris* adhesins the retention module itself docks onto the protease, and that mutations on the module surface reduce cleavage more than a mutation in the targeting helix does. We would not expect the same mechanism in the Lap system, because in both *Desulfovibrio* adhesins the helix runs directly into the cleavage motif whereas LapA, MapA, FrhA and VC0395_0388 all carry a DP-containing turn that further offsets the cleavage motif by eight to nine residues.

In recent years, our model for giant adhesin surface retention has been proposed in many Lap-like systems (27). Guo et al. proposed that MpIBP is anchored by its N-terminal region, with a β-sandwich domain roughly 28 Å in diameter across preventing its full release through the outer-membrane pore due to steric hindrance (15). The same arrangement appears well beyond the LapA and MpIBP systems. Of the adhesins predicted to be LapG substrates, roughly half are encoded next to a TolC-family channel, and in all 13 pairs we modeled, spanning *Shewanella*, *Saccharophagus*, *Bordetella*, *Legionella*, *Sulfurimonas*, and three sulfate-reducing species, the N-terminal module is too wide to pass through the channel of its own secretion system (Fig. 6E). Notably, the MpIBP module falls in the same structural group as those of LapA and MapA (Fig. 6C-E). Additionally, CdrA of *Pseudomonas aeruginosa*, a two-partner-secreted adhesin that is also a LapG substrate, appears to be held in its pore by a different device: a “cysteine hook” formed by an intramolecular disulfide bond (31, 32). Thus, retention by obstruction is therefore not peculiar to LapA. In each case, the claim at the center of the model is the geometry: a folded domain is wide enough to act as a plug to an outer membrane pore.

Finally, by virtue of AlphaFold3, we can obtain a reasonable model of the entire Lap system: the outer membrane pore with the LapA N-terminal domain and inner membrane complex consisting of LapD, the cyclic-di-GMP effector, and a diguanylate cyclase (DGC), an enzyme that catalyze the synthesis of cyclic-di-GMP. More than a dozen DGCs of similar domain architectures have been identified in the *P fluorescens* Pf0-1 genome. With evidence of LapD-DGC interaction via bacterial 2-hybrid assays and in the case of GcC immunoprecipitation assays, we previously hypothesized the presence of a cdG signaling hub on the inner membrane with a stoichiometry of 2LapG:4LapD:2DGC (33, 34). Here we use GcbC, a relatively well understood DGC with a known signaling ligand (citrate) (35), as a representative DGC. Together, these results allow us to illustrate a satisfyingly complete model of LapA cell surface retention and release, built entirely from native sequences and our proposed stoichiometries for each complex (Fig. 7). Overall, our results suggest that the N-terminus of LapA in the periplasm is a dynamic system. The retention module anchors LapA in its outer membrane channel, while the linker and the helix govern how readily LapG can reach and bind the cleavage motif. Since the di-alanine cleavage motif of LapA sits in the periplasm and the bulk of the adhesin is already in the extracellular space, a single cleavage event is enough for the release of the adhesin.

**Figure 7.**
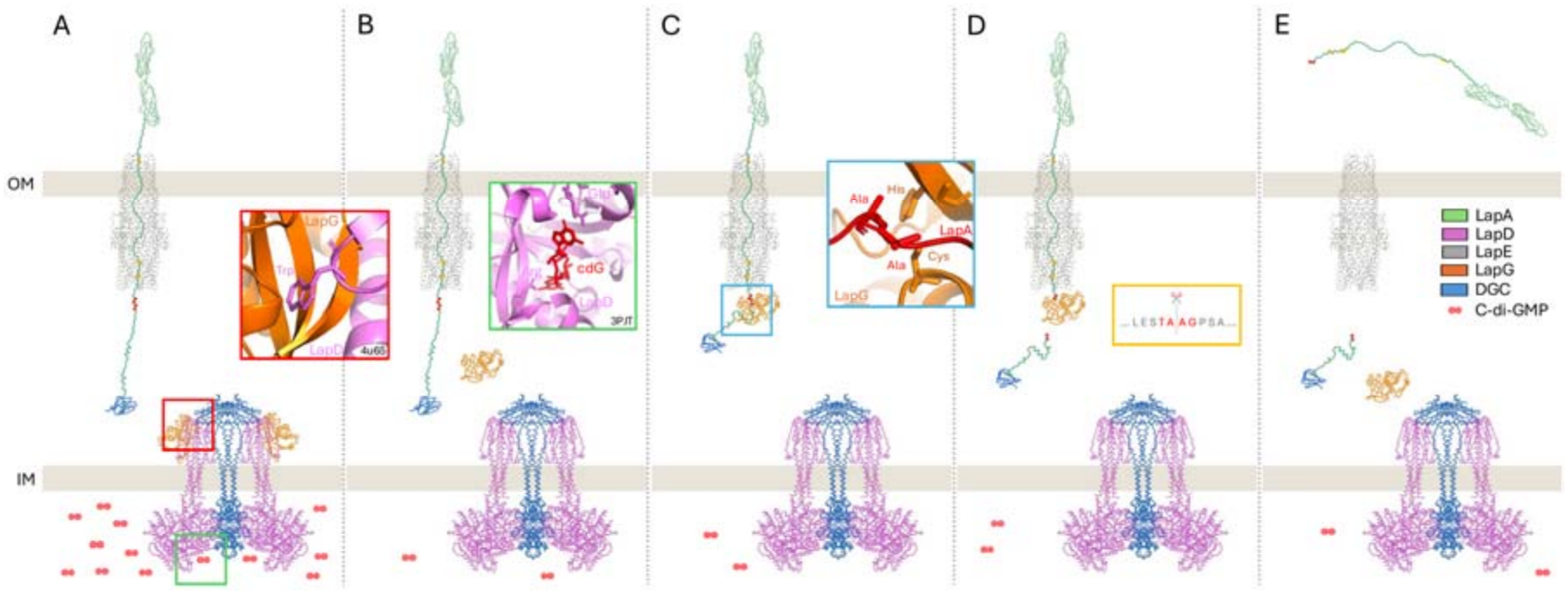
Integrated model of LapA processing during biofilm formation and dispersal. **(A)** During biofilm-forming, high c-di-GMP (inset, green)): LapD binds and sequesters the periplasmic protease LapG at the inner membrane (inset, red). LapA is held at the outer membrane as a stalled secretion intermediate: its N-terminal retention module is too wide to pass through the LapE pore, so the adhesin remains displayed at the cell surface while the intact TAAG cleavage motif sits exposed in the periplasm. **(B)** A reduction in the level of cytoplasmic c-di-GMP level releases LapG from LapD, and LapG is free to target the TAAG motif of LapA in the periplasm. **(C)** Free LapG docks on to the LapA TAAG motif via the short helical structure at position 87-96, near the periplasmic opening of LapE. **(D)** LapG cleaves LapA within the TAAG motif between the two alanines (inset, yellow), separating the N-terminal retention fragment from the C-terminal adhesin. **(E)** The released adhesin diffuses away from the cell surface; the N-terminal retention fragment remains in the periplasm and LapG returns to the free periplasmic pool. Outer and inner membranes are drawn as bands with the periplasm between them (inter-membrane spacing not to scale); all proteins are shown as Cα traces. The inner-membrane complex comprises LapD, DGC (GcbC), and LapG, with cytoplasmic c-di-GMP indicated by red double hexagons. The LapA–LapE (1:1) intermediate and the LapD–DGC–LapG receptor complex (4:2:2) are AlphaFold3 models (see Methods); the structure of the RM is independently supported by NMR (Figure 2), whereas the inner-membrane complex is included to show subunit composition and membrane topology. The interface geometry is not resolved at high confidence.

## Materials and Methods

### Bacterial strains and plasmid

*P. fluorescens* Pf0-1 and its derivatives were used for all biofilm experiments: wild-type Pf0-1, an in-frame deletion of *lapG*, and LapA_Δflex_ variant constructed for this study. *Escherichia coli* BL21(DE3) was used for expression of the LapA retention module domain constructs. Strains were routinely grown in lysogeny broth (LB) at 30 °C for *P. fluorescens* and 37 °C for *E. coli*. Gentamicin was used where appropriate at 10 µg/ml for *E. coli* and 30 µg/ml for *P. fluorescens*. Carbenicillin was used where appropriate at 50 µg/ml for *E. coli* and 250 µg/ml for *P. fluorescens*. LapA_Δflex_ carries an in-frame chromosomal deletion of codons 166–200 of *lapA* (Pfl01_0133), removing 35 residues from the linker region between the N-terminal retention module and the first RTX repeat. Approximately 1,000 bp immediately upstream and downstream of the deleted region were amplified and assembled into the *sacB*-based allelic-exchange vector pMQ30 by Gibson assembly, and the resulting plasmid was introduced into *E. coli* S17 for conjugation into *P. fluorescens* Pf0-1. Merodiploids were selected on LB agar with gentamycin and resolved by counterselection on LB agar (without NaCl) with 10% sucrose. The deletion mutation was confirmed by PCR, with at least one primer outside the region of recombination, followed by Sanger sequencing. The LapA retention module was expressed from pARS6, a vector provided by the laboratory of Dr. Dean Madden (Dartmouth).

### Biofilm assay

Biofilm formation was measured by crystal violet staining of 96-well plates with bacteria grown in K10 medium. K10T medium consists of 50 mM Tris-HCl (pH 7.4), 0.2% (w/v) Bacto tryptone, 0.15% (v/v) glycerol and 0.61 mM MgSO4, and contains 0.14 mM inorganic phosphate. K10T medium was prepared from concentrated stocks and sterilized through a 0.22 µm filter. For the biofilm assays, *P. fluorescens* strains were struck onto LB plates and grown overnight, then single colonies were picked and grown overnight in liquid LB with shaking. 1.5 µl of each overnight culture was added to 100 µl of K10T medium in a 96-well U-bottom polystyrene plate (Corning), and the plates were covered and incubated statically in a humidified chamber at 30 °C for 6 h. The liquid was then discarded, and the wells were stained with 125 µl of 0.1% (w/v) crystal violet for 15 min at room temperature and rinsed with water twice. The wells are then dried at 37 °C for at least 1 h, and the stain was dissolved in 150 µl of destaining solution containing water, methanol and acetic acid (45:45:10 by volume) for 5 min at room temperature, 100 µl was transferred to a flat-bottomed 96-well plate, and the OD550 was recorded via a spectrophotometer against a destaining-solution blank. Data are the mean ± standard deviation of biological replicates, each the mean of 3 technical wells: 4 replicates in Fig. 3D and 3 in Fig. 5E. Significance was assessed by one-way analysis of variance with Tukey’s multiple-comparisons test for Fig. 3D, and by unpaired Welch’s t tests of each strain against wild type, uncorrected for multiple comparisons, for Fig. 5E.

### Protein expression and purification

The retention module (RM; LapA_AA1–66_) was expressed in *E. coli* BL21(DE3) as an N-terminal 10xHis–SUMO fusion from pARS6 (Carbenicillin). For isotopically labelled protein, cells were grown in M9 minimal medium containing 0.5 g/L ¹CNH4Cl and 0.4% (w/v) ¹³C6-glucose as the sole nitrogen and carbon sources and supplemented with 2 mM MgSO4, 0.1 mM CaCl_2_, 10 mg/L thiamine, 1 mg/L biotin, 1× MEM vitamins and 1× trace element solution containing FeCl_3_ (31µM), ZnCl_2_ (6.2 µM), CuCl_2_ (760 nM), CoCl_2_ (420 nM), H_3_BO_3_ (1.62 µM), MnCl_2_ (81 nM) and EDTA (134 µM). A 20 ml overnight LB+ Carbenicillin culture was pelleted, resuspended in 50 ml of the same medium, and used to inoculate four 950 ml of M9 medium with Carbenicillin. Cultures were grown at 37 °C to an OD600 of 0.8, induced with 1 mM IPTG, and harvested after 18 h at 25 °C. Cells were lysed by a microfluidizer in lysis buffer containing Tris (50mM), NaCl (300 mM), Lysozyme (1 mg/mL) and adjusted to pH 8. The lysate was clarified of cellular debris by centrifugation at 35,000 rcf for 45 min at 4°C.

The fusion protein was captured on 5 ml of Nickel-nitrilotriacetic acid (Ni-NTA) column resin in binding buffer containing and Tris (50 mM), NaCl (300 mM) and imidazole (10 mM), washed with the same buffer with 50 mM imidazole, and eluted with 500 mM imidazole. The 10×His–SUMO tag was cleaved with SUMO protease in elution buffer for 16 h while dialyzing into buffer without imidazole (1:100) with a dialysis cassette (3kDa) at 4°C, stirring gently. The released tag and the his-tagged protease were removed on a second Ni-NTA step, with the purified protein collected in the flow-through, and the sample was then applied to a Superdex 200 Increase 10/300 GL column in running buffer containing Tris (10 mM) and NaCl (20 mM). Peak fractions were pooled and concentrated to ∼20 mg/mL. Deuterated water (D_2_O) was added to immediately before NMR data collection.

### NMR spectroscopy and data processing

Spectra were recorded on a Bruker Avance III HD 800 spectrometer (¹H 800.05 MHz) fitted with a 5 mm CP TCI triple-resonance inverse cryoprobe with triple-axis gradients, at Biomolecular Nuclear Magnetic Resonance Facility at The Advanced Science Research Center. Samples contained 20 mg/mL ¹³C,¹CN-RM in NMR buffer containing Bis-Tris (10 mM), NaCl (20 mM), adjusted to pH 6 with NaOH in HCO/DCO. NMR experiments, spectra processing and resonance assignments are described in detail in SI Appendix.

### NMR tests of the predicted model

Two independent tests were applied to the AlphaFold 3 model. The first asks whether the backbone torsion angles implied by the chemical shifts agree with the model and the second asks not only whether the cross-strand contacts the model predicts are present in the NOESY data, but whether each is better supported than the contacts the same two strands would make if the register were shifted by one or two residues.

#### Local structure

TALOS-N backbone torsion angles were compared with those of the model residue by residue. A residue was counted as agreeing when both φ and ψ lay within 30° of the model value.

#### Cross-strand pairing

Predicted contacts were the cross-strand proton pairs that the model places within 3.0 Å (Hα–Hα), 3.5 Å (HN–HN) or 3.6 Å (Hα–HN, both residues in β-strands), measured on model 0 after adding hydrogens with Hydride 1.2.3. For each predicted pair of protons, decoys were generated by shifting the same pair by one or two residues along either strand, keeping only decoys that the model places at least 5 Å apart. The score for a pair was the symmetric local-maximum NOE intensity at its two expected positions, and a pair was counted only when both partners had assigned shifts separated by at least 0.20 ppm from every decoy partner. Strand definitions came from DSSP 4.2.2 run on the model.

### Protein structure prediction

All protein complex structures in this work were predicted with AlphaFold 3 on the AlphaFold Server using default parameters. Five models were generated and ranked for each prediction. The chains and stoichiometries submitted, the model used, and the per-prediction confidence statistics are given in SI Appendix, Table S2.

The retention module was predicted on its own, as LapA construct residues 1–66. The model used has a mean per-atom pLDDT of 91.8 and is the model used for every NMR comparison and geometric measurement reported in this work.

The composite model of the LapA N terminus within the LapE channel was predicted from LapA construct residues 1–386 together with three copies of mature LapE. The model used has an interface predicted TM-score of 0.71, a predicted TM-score of 0.76 and no clashes. Confidence is strongly non-uniform across this prediction: mean pLDDT is 89.2 for LapE against 61.2 for LapA, falling to 49.3 over LapA 121–180 and to 35.1 and 51.8 over the first and second linker helices respectively. The LapE trimer, the retention-module fold, the repeat fold and the extent of the two linker helices are kept for the final structure; the register in which LapA is threaded through the channel and the path it follows are not and were chosen as described below.

The LapA–LapG complex was predicted from LapA construct residues 72–120 with full-length LapG. This model is the starting structure for every simulation reported in this work.

The inner-membrane receptor complex depicted in Figure 6 was predicted as four copies of LapD, two of a diguanylate cyclase (GcbC, Pf0-1_4666) and two of LapG. That stoichiometry was specified in the job, and the prediction does not resolve how the subunits are arranged: the interface predicted TM-score is 0.31 and the predicted TM-score 0.37 for the complex, while the chain-pair interface TM-score between LapD and the cyclase is 0.12 at a minimum chain-pair predicted aligned error of 28–31 Å. Only one of the five returned models is free of clashes, and that is the model shown.

### Composite model building and validation

The composite model of LapA threaded through LapE was built on model 4 of the AlphaFold 3 job described above and is a depiction instead of a prediction: AlphaFold 3 supplies the LapE trimer and the folds of the retention module, the repeats and the two linker helices, whereas the threading register and the path of the chain through the channel were chosen here. Registers were scanned by sliding the chain one residue at a time and scoring steric fit at the two constrictions (0.4 Å tolerance). The two travel limits were obtained by sliding LapA along the channel axis until a folded element met LapE.

For the LapG-bound model, LapG and LapA residues 87–112 from the AlphaFold 3 complex used to start the MD simulations were superposed onto the reference model on TAAG ± 3 residues and turned to run down the channel, and the flanking chain was re-joined to them. The Δflex and Map system models were built in the same way from the deletion construct (construct residues 159–193 removed).

All models were energy-minimized in OpenMM 8.2 (AMBER ff14SB) with LapE fixed and LapA restrained, stepping the restraints down from ten times their target force constants, to a tolerance of 10 kJ mol⁻¹ nm⁻¹. Validation with cctbx-base 2025.11 placed 97.8% of residues in favored Ramachandran regions and found no heavy-atom clashes in any model.

### Channel and module geometry

All geometry was measured on the composite model in a frame in which z = 0 is the midplane of the outer-membrane hydrocarbon core, with +z toward the periplasm. All dimensions in this work are reported as diameters and all are measured to van der Waals surfaces using Bondi radii (C = 1.70 Å, N = 1.55 Å, O = 1.52 Å, S = 1.80 Å).

#### Outline of the retention module

For a given axis direction, the radius of the smallest cylinder enclosing a rigid body equals the radius of the smallest circle enclosing its atoms projected onto the plane perpendicular to that axis. Each atom was represented as a disc of its van der Waals radius and the two-dimensional problem solved exactly by Welzl’s randomized algorithm. The radius was evaluated over 4,000 directions spread on the sphere by the Fibonacci construction and the minimum refined locally. This gives the smallest enclosing cylinder of 32.2 Å in diameter and 37 Å long.

#### Free diameter of the channel

The lumen was profiled as the largest empty disc centered on the trimer axis in each 1 Å slab along z, measured to van der Waals surfaces. The periplasmic gate is 5.2 Å across at z = +92.5 Å, the extracellular constriction 4.4 Å at z = −22.5 Å, and the widest point of the channel 30.4 Å at z = +11.5 Å. The narrowest point of the channel is therefore the extracellular constriction. The folded module exceeds even the widest point of the lumen, by 1.8 Å in diameter.

#### Cross-sections

The sections in Figure 1 are true-plane cuts at z = −22, 0, +40 and +92 Å, each the intersection of the plane with the van der Waals volume closed with a 1.4 Å probe

### Molecular dynamics simulations

Simulations were run in OpenMM 8.2 with the AMBER ff14SB force field and TIP3P-FB water, starting from model 0 of the AlphaFold 3 LapA–LapG complex. The complex was solvated in an 86.8 Å cubic box with Na⁺ and Cl⁻ ions to neutralize the charge (62,317 atoms); the apo controls were prepared with PDBFixer (10 Å padding, 150 mM NaCl) in a rectangular box sized to the extended chain. Electrostatics used particle-mesh Ewald with a 1.0 nm cutoff, bonds to hydrogen were constrained, and hydrogen masses were repartitioned to 1.5 amu for a 2 fs timestep, with a Langevin middle integrator at 300 K. The LapG backbone (N, Cα, C) was restrained to its starting position (10 kcal mol⁻¹ Å⁻²) throughout. Each system was minimized, heated from 10 to 300 K over 50 ps, and equilibrated for 50 ps at constant volume and 500 ps at 1 bar (Monte Carlo barostat) before production. Each construct was run for 50 ns. One trajectory was run per construct: every ± value is a fluctuation within one trajectory instead of variation between runs.

### Simulation construct design

The simulated LapA chain is construct residues 72–120, and LapG is residues 52–251. The Δhelix removes construct residues 72–96, the binding helix and the 15 residues before it, and trims aa 119–120. The other five constructs replace only the ten helix residues (VEELQQAIAA) at native length. Scrambles 1–3 (EVAAILAQQE, EAQEAAVQLI, EAQEQLAAIV) are permutations of the native sequence, so their helix-propensity sum (36) is unchanged. They differ from native at 8–10 of the 10 positions and were selected from 50 candidates to match native AGADIR-predicted helicity (pyagadir). LoopA (Q92P) and LoopB (L90N, Q92P, A95P) add prolines to abolish helicity. All five were built by in-place mutagenesis (PyMOL 3.1.3) of frame 0 of the native production trajectory, leaving the backbone and every other atom untouched. The complexes were then re-solvated and re-equilibrated, with same parameters used as above.

### Simulation analysis and statistics

Trajectories were analyzed with MDAnalysis 2.10.0 (Python 3.11). Interface contacts are heavy-atom pairs within 4.5 Å between LapA and LapG, and hydrogen bonds used a 3.2 Å donor–acceptor and 135° angle cutoff. The cleavage-motif distance runs from the center of mass of the TAAG heavy atoms and the Cα of LapG Cys84. Helix content is the fraction of frames in which all ten helix residues lie in the α region (φ −100° to −20°, ψ −80° to 0°), sampled every 50 ps. The first 30 ns of each trajectory were discarded, and means are taken over 30–50 ns. For Fig. 5D, each construct’s 30–50 ns window was divided into five consecutive 4 ns blocks, and its block means were compared with those of native by Welch’s t-test.

## Acknowledgments

We would like to thank Dr. Sherry Kuchma, Dr. Christopher Geiger, Dr. Alexander Pastora and Dr. Holger Sondermann for numerous helpful discussions and for comments on an earlier draft of this manuscript; Dr. Andreia Ferreira Verissimo, Dr. Susu He, Dr. Zdenek Svindrych and Dr. Adam Simard for their insights and assistances for the protein expression and purification; Dr. Emanuele Scalone for the assistances and guidance on setting up the molecular dynamics simulation workflow. We would like to thank Dr. Angela Kull for generously sharing materials needed for protein purification, Dr. Dean Madden and his laboratory (Dr. Adam Simard, Zefeng Nie) for generously sharing the expression vectors and primers for protein expression and for providing the Cth protease for protein purification. This work was supported by NIH grant R01AI168017 to GAO. The Molecular Biology Core was supported by NIH grant P30CA023108. The Institute for Biomolecular targeting (BioMT) scientific core was supported by NIH NIGMS grant P20-GM113132 and P30-GM165328.

## Author Contributions

Y.F. and G.A.O. designed research; Y.F. and D.F. performed research; Y.F. and D.F. analyzed data; and Y.F. and G.A.O. wrote the paper.

## References

1. M. E. Davey, G. A. O’Toole, Microbial biofilms: from ecology to molecular genetics. Microbiol. Mol. Biol. Rev. 64, 847–867 (2000).

2. G. O’Toole, H. B. Kaplan, R. Kolter, Biofilm formation as microbial development. Annu. Rev. Microbiol. 54, 49–79 (2000).

3. S. Katharios-Lanwermeyer, G. A. O’Toole, Biofilm maintenance as an active process: evidence that biofilms work hard to stay put. J. Bacteriol. 204, e00587–21 (2022).

4. S. Guo et al., Conserved structural features anchor biofilm-associated RTX-adhesins to the outer membrane of bacteria. FEBS J. 285, 1812–1826 (2018).

5. T. J. Smith, M. E. Font, C. M. Kelly, H. Sondermann, G. A. O’Toole, An N-terminal retention module anchors the giant adhesin LapA of Pseudomonas fluorescens at the cell surface: a novel subfamily of type I secretion systems. J. Bacteriol. 200, e00734–17 (2018).

6. A. J. Collins, A. B. Pastora, T. J. Smith, G. A. O’Toole, MapA, a second large RTX adhesin conserved across the pseudomonads, contributes to biofilm formation by *Pseudomonas fluorescens*. J. Bacteriol. 202, e00277–20 (2020).

7. S. M. Hinsa, M. Espinosa-Urgel, J. L. Ramos, G. A. O’Toole, Transition from reversible to irreversible attachment during biofilm formation by *Pseudomonas fluorescens* WCS365 requires an ABC transporter and a large secreted protein. Mol. Microbiol. 49, 905–918 (2003).

8. R. D. Monds, P. D. Newell, R. H. Gross, G. A. O’Toole, Phosphate-dependent modulation of c-di-GMP levels regulates *Pseudomonas fluorescens* Pf0-1 biofilm formation by controlling secretion of the adhesin LapA. Mol. Microbiol. 63, 656–679 (2007).

9. T. Thanabalu, E. Koronakis, C. Hughes, V. Koronakis, Substrate-induced assembly of a contiguous channel for protein export from *E. coli*: reversible bridging of an inner-membrane translocase to an outer membrane exit pore. EMBO J. 17, 6487–6496 (1998).

10. V. Koronakis, C. Hughes, E. Koronakis, Energetically distinct early and late stages of HlyB/HlyD-dependent secretion across both *Escherichia coli* membranes. EMBO J. 10, 3263–3272 (1991).

11. C. D. Boyd, D. Chatterjee, H. Sondermann, G. A. O’Toole, LapG, required for modulating biofilm formation by *Pseudomonas fluorescens* Pf0-1, is a calcium-dependent protease. J. Bacteriol. 194, 4406–4414 (2012).

12. C. D. Boyd et al., Structural features of the *Pseudomonas fluorescens* biofilm adhesin LapA required for LapG-dependent cleavage, biofilm formation, and cell surface localization. J. Bacteriol. 196, 2775–2788 (2014).

13. P. D. Newell, C. D. Boyd, H. Sondermann, G. A. O’Toole, A c-di-GMP effector system controls cell adhesion by inside-out signaling and surface protein cleavage. PLoS Biol. 9, e1000587 (2011).

14. R. Simm, M. Morr, A. Kader, M. Nimtz, U. Römling, GGDEF and EAL domains inversely regulate cyclic di-GMP levels and transition from sessility to motility. Mol. Microbiol. 53, 1123–1134 (2004).

15. S. Guo et al., Structure of a 1.5-MDa adhesin that binds its Antarctic bacterium to diatoms and ice. Sci. Adv. 3, e1701440 (2017).

16. V. Koronakis, A. Sharff, E. Koronakis, B. Luisi, C. Hughes, Crystal structure of the bacterial membrane protein TolC central to multidrug efflux and protein export. Nature 405, 914–919 (2000).

17. J. Jumper et al., Highly accurate protein structure prediction with AlphaFold. Nature 596, 583–589 (2021).

18. J. Abramson et al., Accurate structure prediction of biomolecular interactions with AlphaFold 3. Nature 630, 493–500 (2024).

19. K. M. Ruff, R. V. Pappu, AlphaFold and implications for intrinsically disordered proteins. J. Mol. Biol. 433, 167208 (2021).

20. M. G. Dobb, α-Helix in fibrous proteins. Nature 207, 293 (1965).

21. L. Pauling, R. B. Corey, H. R. Branson, The structure of proteins: two hydrogen-bonded helical configurations of the polypeptide chain. Proc. Natl. Acad. Sci. U.S.A. 37, 205–211 (1951).

22. Y. Bai, J. S. Milne, L. Mayne, S. W. Englander, Primary structure effects on peptide group hydrogen exchange. Proteins 17, 75–86 (1993).

23. K. Wüthrich, NMR of Proteins and Nucleic Acids (John Wiley & Sons, 1986).

24. A. C. Ratliff et al., High resolution cryo-EM structure of the *Pseudomonas aeruginosa* OprM multidrug efflux pump provides target for rational inhibitor design. J. Struct. Biol. X 14, 100152 (2026).

25. D. Chatterjee, C. D. Boyd, G. A. O’Toole, H. Sondermann, Structural characterization of a conserved, calcium-dependent periplasmic protease from *Legionella pneumophila*. J. Bacteriol. 194, 4415–4425 (2012).

26. H. B. Bürgi, J. D. Dunitz, E. Shefter, Geometrical reaction coordinates. II. Nucleophilic addition to a carbonyl group. J. Am. Chem. Soc. 95, 5065–5067 (1973).

27. Y. Fu, G. A. O’Toole, Hold on tight: control of giant surface adhesin retention and release by gram-negative bacteria. J. Bacteriol., 10.1128/jb.00513-26 (2026).

28. C. Andersen et al., Transition to the open state of the TolC periplasmic tunnel entrance. Proc. Natl. Acad. Sci. U.S.A. 99, 11103–11108 (2002).

29. V. N. Bavro et al., Assembly and channel opening in a bacterial drug efflux machine. Mol. Cell 30, 114–121 (2008).

30. M. E. Font et al., Structural analyses uncover protease-adhesin interactions and c-di-GMP receptor regulation in sulfate-reducing bacteria. Nat. Commun. 17, 3564 (2026).

31. B. R. Borlee et al., *Pseudomonas aeruginosa* uses a cyclic-di-GMP-regulated adhesin to reinforce the biofilm extracellular matrix. Mol. Microbiol. 75, 827–842 (2010).

32. R. B. Cooley et al., Cyclic di-GMP-regulated periplasmic proteolysis of a *Pseudomonas aeruginosa* type Vb secretion system substrate. J. Bacteriol. 198, 66–76 (2016).

33. K. M. Dahlstrom, K. M. Giglio, A. J. Collins, H. Sondermann, G. A. O’Toole, Contribution of physical interactions to signaling specificity between a diguanylate cyclase and its effector. mBio 6, e01978–15 (2015).

34. K. M. Dahlstrom, G. A. O’Toole, A symphony of cyclases: specificity in diguanylate cyclase signaling. Annu. Rev. Microbiol. 71, 179–195 (2017).

35. D. Giacalone et al., Ligand-mediated biofilm formation via enhanced physical interaction between a diguanylate cyclase and its receptor. mBio 9, e01254–18 (2018).

36. C. N. Pace, J. M. Scholtz, A helix propensity scale based on experimental studies of peptides and proteins. Biophys. J. 75, 422–427 (1998).

