## Supplemental Figures & Methods for "Retention and Release of a Giant RTX Adhesin"

PNAS

Retention and Release of the Giant RTX Adhesin LapA by *Pseudomonas fluorescens*

George A. O'Toole
Email: georgeo@dartmouth.edu


**This PDF file includes:**

Supporting text
Figures S1 and S2
Tables S1 and S2
SI References

### Supplemental Methods

#### Structural studies of the LapA retention module via Nuclear Magnetic Resonance

The triple-resonance experiments used for assignment were acquired at 293.2 K in one session: a constant-time HNCACB with WATERGATE water suppression (32 scans, 13% non-uniform sampling, approximately 14 h) and a CBCA(CO)NH (32 scans, 12% non-uniform sampling, approximately 12 h 40 min), together with a 2D $^{1}H$-$^{15}N$ fast HSQC (8 scans) and a 2D constant-time $^{13}C$ HSQC (32 scans). All NOESY and TOCSY experiments were acquired at 298.2 K in an earlier session on the same sample. The NOESY experiments were a 3D $^{15}N$-edited NOESY-HSQC (8 scans, uniformly sampled, 32 complex $^{15}N$ and 64 complex $^{1}H$ increments) and a 3D aliphatic $^{13}C$-edited NOESY-HSQC (32 scans, 40% sampling of 700 of 1,750 points, 35 complex $^{13}C$ and 50 complex $^{1}H$ increments), both with a 120 ms mixing time. The TOCSY experiments were a 3D HCCH-TOCSY (16.3 ms DIPSI-3 mixing, 16 scans, 12% non-uniform sampling of 614 of 5,120 points, 40 complex $^{13}C$ and 128 complex $^{1}H$ increments) and a 3D (H)CCH-TOCSY (the same mixing, 16 scans, 12% sampling of 384 of 3,200 points, 50 complex increments on the directly attached $^{13}C$ and 64 on the TOCSY-transferred $^{13}C$).

Spectra were processed in NMRPipe 12.6 Rev 2026.002, with non-uniformly sampled dimensions reconstructed by SMILE 2.1 Rev 2019.337 (nusPipe) using 50% extrapolation and nSigma 5. Peak analysis used nmrglue 0.11 under Python 3 with numpy 2.4.

$^{1}H$ shifts were referenced indirectly to the water resonance at 4.771 ppm (298.2 K) or 4.819 ppm (293.2 K), with $^{13}C$ and $^{15}N$ referenced through the corresponding DSS frequency ratios. $^{13}C$ carriers were taken from the hardware channel offset, not from the per-dimension acquisition parameters, which place every carbon 2.0 ppm high for the HCCH-TOCSY. Processed in this frame, the 298.2 K TOCSY spectra agree with the 293.2 K triple-resonance frame to within 0.004 ppm in $^{1}H$ and 0.07 ppm in $^{13}C$ for Hα, CA, CB and the methyls, so the two sessions are treated as one frame for those nuclei.

Quadrature in the indirect dimensions was echo-antiecho in the first indirect dimension of the NOESY-HSQC and constant-time $^{13}C$ HSQC spectra and in the $^{15}N$ dimension of the CBCA(CO)NH, and States-TPPI in every other indirect dimension, including both $^{13}C$ dimensions of the TOCSY spectra and every indirect $^{1}H$ dimension. The data were processed accordingly. In the HCCH-TOCSY the sequence increments the $^{1}H$ F1 phase by −90° per $t_1$ point, which displaces that carrier by one quarter of the sweep width. The F1 carrier was therefore set to 1.772 ppm, not to the water frequency. The $^{1}H$-$^{15}N$ HSQC shown in Figure 2A was processed in the 293.2 K referencing frame ($^{1}H$ carrier 4.819 ppm, $^{15}N$ carrier 119.115 ppm), in which all 62 assigned amides coincide with observed peaks to within a median of 0.003 ppm in both dimensions.

#### Resonance assignment

Peaks were picked from the processed spectra with nmrglue and grouped into amide spin systems, each carrying CA and CB shifts for residue $i$ and residue $i - 1$ from the HNCACB and CBCA(CO)NH spectra.

Backbone assignment was then carried out by a probabilistic search. A candidate placement of a spin system at a sequence position was scored by two terms. The residue-type term is the log-likelihood of the system's CA and CB shifts under per-residue-type BMRB averages, with glycine systems allowed only at glycine positions, Pro20 scored from proline statistics, and Met1 given doubled standard deviations because it is the free N terminus. The sequential-link term is the log-likelihood ratio, against a chance match drawn uniformly over 20 ppm (CA) and 50 ppm (CB), of the differences $\mathrm{CA}_{i}(s) - \mathrm{CA}_{i-1}(t)$ and $\mathrm{CB}_{i}(s) - \mathrm{CB}_{i-1}(t)$ under normal distributions of 0.15 and 0.20 ppm. A pair beyond four standard deviations is penalized as a chain break, and no link is permitted across Pro20. One-to-one maps of spin systems onto sequence positions were optimized by simulated annealing from 20 independent restarts. Only the 62 strongest systems entered the search. Weaker systems, dominated by CBCA(CO)NH intensity, were placed afterwards against the converged result. Per-residue confidence is the loss in total score when the assigned system is forbidden at that position and the search is re-run. The link standard deviations, the break penalty and the four-sigma cutoff are judgment calls and are recorded with the output.

Assignments cover 62 of the 64 non-proline residues (V4-S66). S2 is unassigned and S3 is tentative, with no observable HSQC peak at its predicted position. Three glutamine side-chain $NH_2$ pairs and the W65 Hε1 indole resonance were also assigned. The $NH_2$ pairs are grouped by their $^{15}N$ apex but not attributed to individual residues.

Hα resonances were taken from the constant-time $^{13}C$-HSQC and accepted only where an intra- or sequential dαN cross peak in a $^{15}N$-NOESY strip confirmed the assignment, which gave 44 residues. Hα for eight further residues (K9, R25, V43, R55, T56, I57, L59, W65) were assigned from the HCCH-TOCSY and (H)CCH-TOCSY alone. Q64 (4.771 ppm) lies on the water resonance and was excluded. Methyl resonances were assigned from the TOCSY spectra. The TOCSY- and NOESY-derived methyl assignments agree wherever both exist (T41, T63, A35, A52, V17, V15). No other side-chain assignments were made, so every proton partner outside the backbone and the methyls is a predicted shift, not a measured one.

Assignment self-consistency and referencing were checked with PANAV as bundled in ANSURR: of 289 shifts none was flagged as deviant or suspicious, every 4-, 5- and 6-residue fragment mapped back to its assigned position, and the re-referencing offsets were −0.29 ppm (CA), −0.03 ppm (CB) and −0.08 ppm (N). Backbone torsion angles were predicted with TALOS-N 4.21 Rev 2016.343.11.31 from the H, N, CA and CB shifts.

#### Validation of the AlphaFold 3 model against the NMR data

*Why the register test needs decoys.* The model is compared with the NOESY data directly, as in the RPF-DP score (1). Agreement with the predicted contacts is not sufficient evidence: even a freely rotating chain accounts for much of a NOESY peak list (2), so finding them would not establish that the register is correct. Each predicted contact is therefore scored against the contacts the same two strands would make one or two residues out of step. A few unambiguous amide-amide contacts are known to be enough to fix a register (3).

*Counts.* The model predicts 35 cross-strand pairs: 15 Hα-Hα, 12 HN-HN and 8 Hα-HN. Twenty-one could be tested: 6, 8 and 7 of each. Of the fourteen that could not, nine had a partner with no assigned shift. Four had their own two shifts within 0.20 ppm of each other, which puts the cross peak on the diagonal. One, D40-Q64, was excluded because the Q64 Hα at 4.771 ppm lies on the water resonance.

*Scoring.* A pair was credited only when signal appeared at both of its expected positions, one on each side of the diagonal, and its score is the lower of the two intensities. Intensities are in units of the noise σ, taken as 1.4826 × the median absolute deviation of the spectrum: $5.03 \times 10^5$ for the $^{13}C$-edited NOESY and $4.955 \times 10^5$ for the $^{15}N$-edited NOESY. Each pair was ranked only against its own decoys.

*Result.* The predicted pair ranked first for 17 of the 21 testable pairs. Each pair is ranked only within its own decoy set, so under the null hypothesis that the model carries no register information a pair with n decoys ranks first with probability $1/(n + 1)$. Decoy sets here run from 2 to 8, and summing these probabilities over the 21 pairs gives 4.6 first ranks expected by chance against the 17 observed (exact Poisson-binomial $P = 7.9 \times 10^{-9}$). By type: 6 of 6 Hα-Hα ($P = 1.9 \times 10^{-5}$), 7 of 8 HN-HN ($P = 3.3 \times 10^{-4}$) and 4 of 7 Hα-HN ($P = 0.045$). Every pair is shown in Figure S2.

*Robustness to the Hα assignment set.* The test was run twice. The first run used only the Hα shifts confirmed by a dαN cross peak in a $^{15}N$-NOESY strip, and ranked the predicted pair first for 15 of 19 pairs ($P = 2.6 \times 10^{-7}$). The second run, reported above, added Hα for eight further residues assigned from HCCH-TOCSY and (H)CCH-TOCSY alone. These are through-bond experiments, so no NOESY data were used for those assignments. The scoring rules and the assignment table were fixed before the second run.

*What the test does not show.* It compares the model’s pairing only with its own one- and two-residue alternatives, so an error that moved both partners of every pair by the same amount would not show up. The 0.20 ppm rule keeps a pair clear of its own decoys but not of every other assigned proton, so a credited peak may still be consistent with another one. In addition, this test measures backbone pairing only, not side chains and not how the two sheets pack together.

### Supplemental Figures

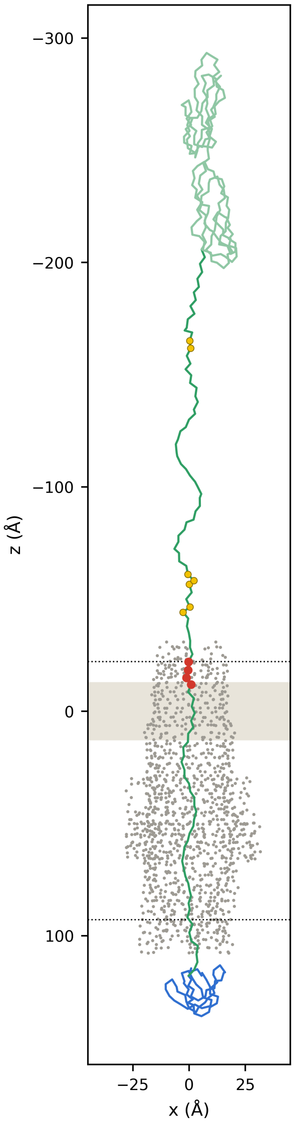


**Figure S1. The outward limit of LapA travel within the LapE channel.**

The composite model at its outward limit, built with the two predicted short helices in the linker region unfolded. At this register, the retention module has reached the periplasmic opening of the channel and cannot slide any further outward. As a result, the TAAG motif sits roughly 110 Å past the periplasmic gate near the extracellular constriction, completely out of reach of LapG. Colors match Figure 1 D.

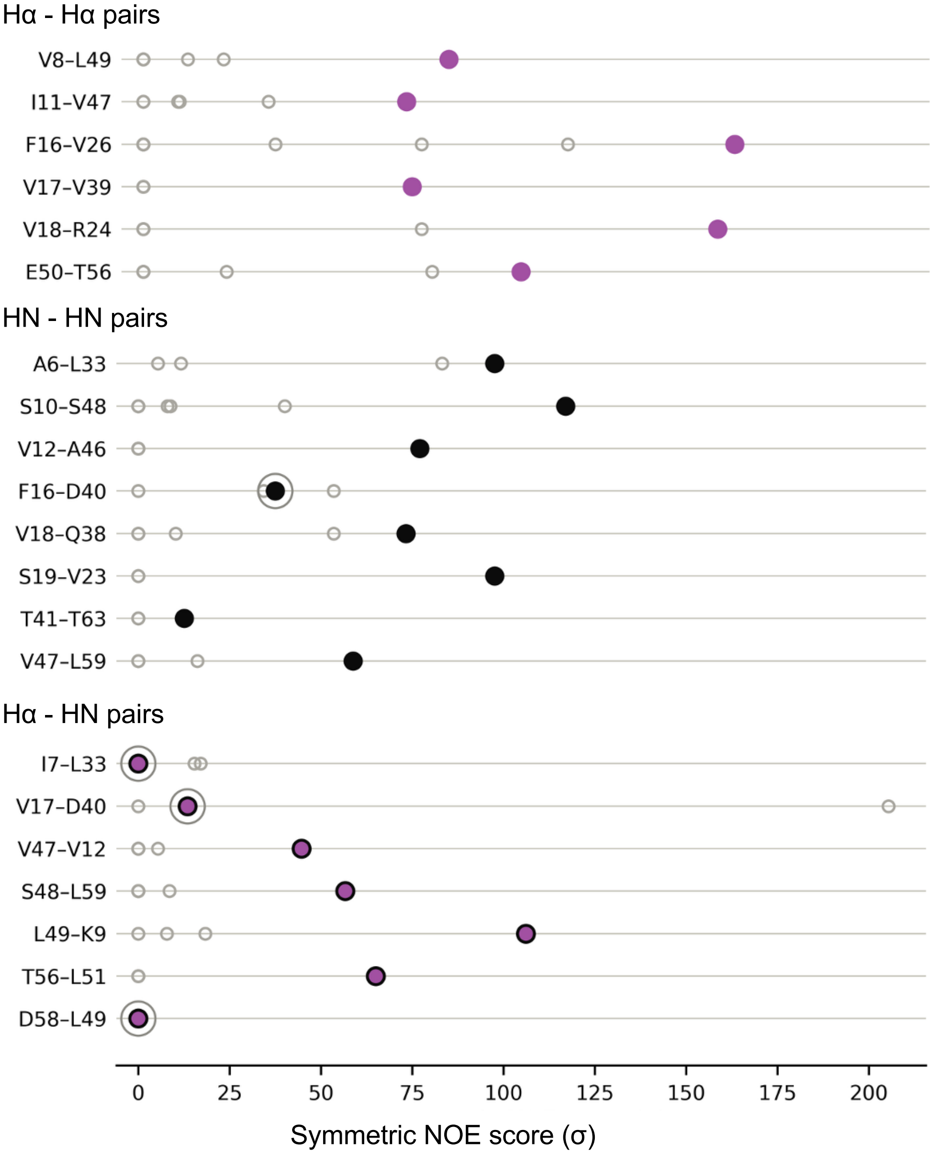


**Fig. S2. Every testable cross-strand pair against its own register-shifted decoys.**

One row per predicted pair, grouped by contact type. Filled circles are the pairs the AlphaFold 3 model predicts (Hα-Hα purple, HN-HN black, Hα-HN purple with a black outline). Open grey circles are that pair’s own decoys, the same two strands paired one or two residues out of step. The score is the symmetric local-maximum NOE intensity at the pair’s two expected cross-peak positions, in units of the spectrum noise $\sigma$. The test is whether the filled circle is the right-most point in its row: it is for 17 of the 21 pairs, against 4.6 expected by chance ($p = 7.9 \times 10^{-9}$). A grey ring marks the four pairs where it is not. A pair is not testable, and is not shown, when a partner has no assigned shift, when the pair's own two shifts fall within 0.20 ppm of each other, so the cross peak sits on the diagonal, or when a shift lies on the water resonance.

### Tables

**Table S1. Giant adhesin systems discussed in Figure 6.**

| Adhesin | Organism | Fold class | Module | Module Ø (Å) | Cleavage motif | Channel | Channel Ø (Å) | Margin (Å) |
| --- | --- | --- | --- | --- | --- | --- | --- | --- |
| **Adhesin-channel pairs (Figure 6E)** | | | | | | | | |
| A0AAJ4A3D9 | *Sulfurimonas xiamenensis* | LapA | 1-85 | 38.9 | TAAG | FJR47_04195 | 31.9 | +7.0 |
| BrtA | *Bordetella bronchiseptica RB50* | LapA | 3-64 | 34.6 | TAAV | BB1191 | 29.2 | +5.4 |
| MapA | *Pseudomonas fluorescens Pf0-1* | LapA | 1-75 | 32.7 | TAAG | MapE | 29.1 | +3.6 |
| RtxA | *Legionella pneumophila str. Paris* | LapA | 1-75 | 34.2 | AAAG | TolC (lpp0754) | 31.9 | +2.3 |
| LapA | *Pseudomonas fluorescens Pf0-1* | LapA | 1-66 | 32.2 | TAAG | LapE | 30.4 | +1.8 |
| Sfri_0436 | *Shewanella frigidimarina NCIMB 400* | LapA | 1-66 | 31.2 | TAAG | Sfri_0433 | 30.0 | +1.2 |
| Sde_1294 | *Saccharophagus degradans 2-40* | LapA | 13-86 | 32.0 | AAAG | Sde_1293 | 31.5 | +0.5 |
| DvhA | *Desulfovibrio vulgaris Hildenborough* | Desulfovibrio | 1-105 | 36.2 | PAAG | DVU1013 | 30.1 | +6.1 |
| Dbac_0006 | *Desulfomicrobium baculatum DSM 4028* | Desulfovibrio | 6-92 | 35.5 | PAAG | Dbac_0010 | 29.6 | +5.9 |
| Dbac_0008 | *Desulfomicrobium baculatum DSM 4028* | Desulfovibrio | 5-90 | 34.0 | PAAG | Dbac_0010 | 29.6 | +4.4 |
| BfsF | *Desulfovibrio vulgaris Hildenborough* | Desulfovibrio | 21-110 | 34.2 | PAAG | DVU1013 | 30.1 | +4.1 |
| Dde_1416 | *Oleidesulfovibrio alaskensis G20* | Desulfovibrio | 8-93 | 33.8 | TAAG | Dde_1415 | 30.8 | +3.0 |
| PA1874 | *Pseudomonas aeruginosa PAO1* | PA1874 | 1-110 | 39.1 | n/a | PA1875 | 29.6 | +9.5 |
| **Modules with no cognate channel identified** | | | | | | | | |
| MpIBP | *Marinomonas primoryensis* | LapA | 12-87 | 31.8-32.8 | PAAG | n/a | n/a | n/a |
| VC0395_0388 | *Vibrio cholerae* | LapA | 6-126 | 39.1 | AAAG | n/a | n/a | n/a |
| PP_0168 | *Pseudomonas putida KT2440* | LapA | 1-71 | 32.8 | TAAG | n/a | n/a | n/a |
| AHA_3491 | *Aeromonas hydrophila ATCC 7966* | LapA | 1-66 | 31.7 | PAAG | n/a | n/a | n/a |
| OCA5_c19890 | *Afipia carboxidovorans OM5* | Desulfovibrio | 19-120 | 36.2 | PAAG | n/a | n/a | n/a |
| SFV72826 | *Desulfovibrio piger* | Desulfovibrio | 1-96 | 33.2 | PAAG | n/a | n/a | n/a |
| PP_0806 | *Pseudomonas putida KT2440* | PA1874 | 1-117 | 37.0 | n/a | n/a | n/a | n/a |

**Table S2. Summary of all AlphaFold 3 predictions used in this work.**

| Job title* | Chains submitted | pLDDT | pTM | ipTM** | Usage |
| --- | --- | --- | --- | --- | --- |
| LapA retention module | 1 × LapA RM (66 aa) | 91.8 | 0.81 | n/a | Fig. 2, all NMR and geometric measurements |
| LapA N terminus + LapE channel | 1 × LapA 1-386 + 3 × mature LapE | 89.2 (LapE) / 61.2 (LapA) | 0.76 | 0.71 | Fig. 1, composite model |
| Inner-membrane receptor complex | 4 × LapD + 2 × GcbC (Pfl01_4666) + 2 × LapG | 72.7 | 0.37 | 0.31 | Fig. 7 |
| MapA 1-450 | 1 × 450 aa | 78.7 | 0.58 | n/a | Fig. 6A, 6B |
| MapE trimer | 3 × 429 aa | 86.4 | 0.89 | 0.88 | Fig. 6B |
| Afipia OCA5 c19850 22-555 | 3 × 534 aa | 74.9 | 0.77 | 0.77 | Fig. 6 |
| Afipia OCA5 c19890 1-450 | 1 × 450 aa | 75.4 | 0.54 | n/a | Fig. 6C-E, retention module |
| AHA 3491 1-450 | 1 × 450 aa | 75.9 | 0.55 | n/a | Fig. 6C-E, retention module |
| BB1186 1-450 | 1 × 450 aa | 74.9 | 0.55 | n/a | Fig. 6C-E, retention module |
| BB1191 24-489 trimer | 3 × 466 aa | 86.2 | 0.90 | 0.89 | Fig. 6E, cognate channel |
| BrtA 1-450 | 1 × 450 aa | 75.7 | 0.56 | n/a | Fig. 6C-E, retention module |
| Dbac 0006 1-450 | 1 × 450 aa | 70.0 | 0.44 | n/a | Fig. 6C-E, retention module |
| Dbac 0008 1-450 | 1 × 450 aa | 78.1 | 0.60 | n/a | Fig. 6C-E, retention module |
| Dbac 0010 24-443 trimer | 3 × 420 aa | 89.0 | 0.92 | 0.90 | Fig. 6E, cognate channel |
| Dde 1415 53-472 trimer | 3 × 420 aa | 89.7 | 0.90 | 0.89 | Fig. 6E, cognate channel |
| Dde 1416 1-450 | 1 × 450 aa | 77.1 | 0.65 | n/a | Fig. 6C-E, retention module |
| Dpiger SFV72826 1-450 | 1 × 450 aa | 80.0 | 0.59 | n/a | Fig. 6C-E, retention module |
| DvhA DVU1012 1-450 | 1 × 450 aa | 73.6 | 0.54 | n/a | Fig. 6C-E, retention module |
| DVU1013 36-456 trimer | 3 × 421 aa | 89.3 | 0.92 | 0.91 | Fig. 6E, cognate channel |
| DVU1545 1-450 | 1 × 450 aa | 73.9 | 0.55 | n/a | Fig. 6C-E, retention module |
| FrhA 1-450 | 1 × 450 aa | 79.6 | 0.58 | n/a | Fig. 6C-E, retention module |
| LapF PP0806 1-450 | 1 × 450 aa | 84.4 | 0.48 | n/a | Fig. 6C-E, retention module |
| PA1874 1-450 | 1 × 450 aa | 83.1 | 0.55 | n/a | Fig. 6C-E, retention module |
| PA1875 33-425 trimer | 3 × 393 aa | 89.0 | 0.92 | 0.91 | Fig. 6E, cognate channel |

| Job title* | Chains submitted | pLDDT | pTM | ipTM** | Usage |
|---|---|---|---|---|---|
| PP0168 1-450 | 1 × 450 aa | 80.4 | 0.55 | n/a | Fig. 6C-E, retention module |
| PP 2558 30-452 trimer | 3 × 423 aa | 89.6 | 0.91 | 0.90 | Fig. 6E, cognate channel |
| PP 2561 1-450 | 1 × 450 aa | 92.2 | 0.91 | n/a | Fig. 6C-E, retention module |
| RtxA lpp0699 1-450 | 1 × 450 aa | 76.9 | 0.56 | n/a | Fig. 6C-E, retention module |
| Sde 1294 1-450 | 1 × 450 aa | 76.0 | 0.52 | n/a | Fig. 6C-E, retention module |
| Sde TolC 23-430 trimer | 3 × 408 aa | 91.3 | 0.92 | 0.92 | Fig. 6E, cognate channel |
| Sfri 0433 29-469 | 3 × 441 aa | 89.6 | 0.91 | 0.91 | Fig. 6E, cognate channel |
| Sfri 0436 1-450 | 1 × 450 aa | 81.6 | 0.56 | n/a | Fig. 6C-E, retention module |
| Sulfurimonas A0AAJ4A3D9 1-450 | 1 × 450 aa | 72.2 | 0.56 | n/a | Fig. 6C-E, retention module |
| Sulfurimonas FJR47 04195 19-436 | 3 × 418 aa | 90.0 | 0.92 | 0.91 | Fig. 6C-E, retention module |
| TolC lpp0754 21-455 trimer | 3 × 435 aa | 88.2 | 0.89 | 0.88 | Fig. 6E, cognate channel |
| VC0395 0388 1-450 | 1 × 450 aa | 79.1 | 0.57 | n/a | Fig. 6C-E, retention module |
| LapA72-120 +LapG | 1 × 49 aa + 1 × 251 aa | 80.4 | 0.73 | 0.63 | Figs. 4 and 5 (starting structure for every MD run) |

* All predictions were run on the AlphaFold Server with default parameters. Statistics are taken from each model’s summary_confidences JSON file, with mean pLDDT scores are computed over all atoms.

** The interface confidence levels (ipTM) are undefined for single-chain predictions.

#### SI References


1. Y. J. Huang, R. Powers, G. T. Montelione, Protein NMR recall, precision, and F-measure scores (RPF scores): structure quality assessment measures based on information retrieval statistics. *J. Am. Chem. Soc.* 127, 1665-1674 (2005).
2. Y. J. Huang et al., Assessment of prediction methods for protein structures determined by NMR in CASP14: impact of AlphaFold2. *Proteins* 89, 1959-1976 (2021).
3. S. Raman et al., NMR structure determination for larger proteins using backbone-only data. *Science* 327, 1014-1018 (2010).
